# Oxygen concentration alters host-pathogen dynamics during *Salmonella* infection of intestinal epithelial cells

**DOI:** 10.64898/2026.12.18.775162

**Authors:** Maria Hänel, Adwoa A. Sey, Marita Meurer, Simone Lipinski, Katrin Künnemann, Nicoletta Schwermann, Michael Hensel, Matthias Lochner, Maren von Köckritz-Blickwede, Guntram A. Grassl

## Abstract

The intestinal epithelium resides within a steep oxygen gradient, yet standard *in vitro* infection models typically utilize atmospheric oxygen levels that fail to replicate this physiological environment. To address this discrepancy, we investigated how oxygen tension influences *Salmonella* Typhimurium (STm) infection dynamics using human colonic HT29-MTX-E12 cells under normoxia (∼21 % O₂), hypoxia (1 % O₂), and anoxia (0 % O₂). We found that low oxygen concentration significantly enhanced STm invasiveness. In contrast, intracellular bacterial survival and replication were markedly impaired under oxygen limitation, associated with elevated host production of reactive nitrogen species (RNS). Infection induced HIF-1α stabilization, nuclear translocation and activity independent of oxygen levels; however, chemical stabilization of HIF-1α with CoCl₂ significantly reduced intracellular bacterial loads, pointing towards an involvement of HIF-1 in bactericidal response in a context dependent manner. Furthermore, oxygen availability dictated intracellular STm morphology; while bacteria formed long filaments under normoxia, this filamentation was absent under oxygen limitation, indicating oxygen-dependent regulation of cell division. These findings underscore the critical impact of oxygen tension on bacterial virulence and host defense, highlighting the necessity of employing physiologically relevant oxygen conditions to accurately recapitulate host-pathogen interactions *in vitro*.

## Introduction

Infections with non-typhoidal serovars of *Salmonella enterica* ssp. *enterica* (NTS) are a global public health concern. They are among the top four leading causes for diarrheal diseases according to the World Health Organization (WHO, 2018), and are responsible for about 215,000 deaths per year, with highest death rates in infants and young children below the age of five (Ikuta et al., 2022). While *Salmonella* infects both animals and humans, livestock and poultry can serve as a reservoir for human infections (Dunn et al., 2022; McLure et al., 2022; Mueller-Doblies et al., 2018). Salmonellosis is a zoonotic and foodborne disease, primarily transmitted via the consumption of contaminated water or food (Boelaert et al., 2018; Peter et al., 2023). This points to an increased risk for people in regions with limited access to safe drinking water and sanitary infrastructure, giving the prevalence of infection also a socioeconomic dimension (Peter et al., 2023; Sanni et al., 2023). One of the predominant NTS serovars is *Salmonella* serovar Typhimurium (STm), a rod-shaped, Gram-negative, facultative intracellular pathogen. STm causes primarily self-limiting gastroenteritis in immunocompetent hosts, while infections can also turn into bacteremia with fatal outcomes in predisposed patients (Ranjan et al., 2026; Tack et al., 2026).

Once STm has reached the intestinal tract after ingestion of contaminated products, the pathogen invades the host cell epithelium. Via a type III secretion system (T3SS-1) encoded on the *Salmonella* pathogenicity island 1 (SPI-1), *Salmonella* injects a set of effector proteins into the host cell, triggering actin rearrangements and membrane ruffling, leading to the engulfment of the pathogen. In the endosome, STm uses a second T3SS-2 encoded on SPI-2, to manipulate the vacuolar compartment to its advantage named the *Salmonella*-containing vacuole (SCV) (Fu et al., 2026; Hume et al., 2017). STm can also escape the SCV and exploit the nutrient-rich cytosol.

The intestinal environment encountered by STm is characterized by significant oxygen limitation. Under physiological conditions, the colonic lumen is nearly anoxic (0 % O₂), whereas the epithelium at the luminal surface remains hypoxic (∼1 % O₂) (Zheng et al., 2015). This oxygen gradient is maintained through a synergistic relationship: anaerobic gut commensals produce short-chain fatty acids (SCFAs), which host colonocytes subsequently catabolize via oxygen-consuming mitochondrial β-oxidation (Litvak et al., 2018).

Hypoxia-inducible factors (HIFs) serve as key regulators under low oxygen conditions, with HIF-1 being the most extensively characterized heterodimer (Depping et al., 2015; Loboda et al., 2012). As a transcription factor, HIF-1 governs the expression of numerous genes involved in barrier integrity, cell proliferation and survival, metabolism, and immune response (P. Lee et al., 2020; McGettrick & O’Neill, 2020; Peyssonnaux et al., 2005; Pral et al., 2021).

On the bacterial side, oxygen availability has been known for more than three decades to govern the *Salmonella* invasion program. The underlying regulation has since been attributed to the global regulators Fnr and ArcA, which coordinate the shift to anaerobic respiration with virulence gene expression (Evans et al., 2011; Fink et al., 2007), to the transcriptional regulator LoiA (Jiang et al., 2019), and to post-translational incapacitation of the SPI-1 repressor HilE (Walter et al., 2025).

The consequences of oxygen limitation reported to date are strikingly dependent on the cell type studied. In murine RAW 264.7 macrophages, the low oxygen tensions found in *Salmonella*-infected gut tissue boost intracellular replication by impairing antimicrobial activity and augmenting bacterial virulence (Jennewein et al., 2015). In porcine IPEC-J2 intestinal epithelial cells, low oxygen availability reduces STm adhesion to the host cell surface (Grzymajło et al., 2023). In human intestinal epithelial cells, by contrast, hypoxia restricts intracellular STm, an effect shown by knockdown of HIF isoforms to require HIF and to proceed through HIF-driven xenophagy (Dowdell et al., 2022), whereas deletion of *Hif1a* in the intestinal epithelium of mice left inflammatory gene expression, bacterial spread and disease outcome unchanged (Robrahn et al., 2022). Several questions therefore remain open. The anoxia that characterizes the colonic lumen has not been examined alongside hypoxia and normoxia in the same epithelial system. The oxygen actually present in such assays, as distinct from the nominal atmosphere, is rarely measured. And bacterial numbers have been the near-exclusive readout, although oxygen is a determinant of bacterial physiology and not only of bacterial fitness.

Here we addressed these points by infecting the mucus-producing human colonic cell line HT29-MTX-E12 with STm and varying the oxygen tension of the infection itself, comparing STm - host interactions under physiologically relevant anoxic and hypoxic conditions with those at ∼21 % O₂, the atmospheric oxygen condition commonly used in *in vitro* infection studies.

## Material and Methods

### Cell culture

Colonic cell line HT29-MTX-E12 (Behrens et al., 2001) was routinely cultured in cell culture medium (DMEM (Gibco; 32966-021), 10 % (v/v) fetal bovine serum (FBS) (Bio&Sell; FBS.S0615), 10 mM HEPES (Gibco; 15630-056)) up to passage 25. Cell culture stocks were stored at -80 °C in cryo vials (70 % cells in cell culture medium, 20 % FBS, 10 % DMSO (Sigma; D2650-100ML).

### Bacterial culture

*Salmonella enterica* serovar Typhimurium SL1344 wildtype strain (STm) (Hoiseth & Stocker, 1981) was used for infection assays. *S*. Typhimurium SL1344 [p4889] [P_EM7_::DsRed P_uhpT_::sfGFP, Amp^R^] dual-reporter strain (STm [p4889]) (Röder & Hensel, 2020) was used for immunofluorescence imaging. For anaerobic and microaerobic overnight (ON) culture, bacteria were grown in 10 mL LB medium standing culture without shaking for 16-17 h at 37 °C, under 0 % O_2_ or ∼21 % O_2_, respectively. For aerobic subculture, 2 mL LB medium in tubes was inoculated from glycerol stock and incubated ON shaking at 37 °C. Sub-culture was prepared by inoculating 2 mL LB 1:30 from ON culture and incubated for 3 h shaking at 37 °C to mid-logarithmic phase.

### Gentamicin protection assay

Cells were seeded in 24 well plate (3×10^5^ cells/well in 500 µL) and incubated ON with 5 % CO_2_ at 37 °C. One hour prior to infection, the plate was placed in the respective environment (37 °C, 3.5 % CO_2_, 0 % O_2_ (anoxic); 37 °C, 5 % CO_2_, 1 % O_2_ (hypoxic); 37 °C, ∼21 % O_2_, 5 % CO_2_ (normoxic)). Medium was exchanged to pre-warmed infection medium (DMEM, 10 % (v/v) FBS, 50 mM HEPES). Medium and phosphate buffered saline with magnesium and calcium (PBS+/+) (Sigma) for anoxic and hypoxic conditions was additionally pre-reduced for 24 h in the hypoxia chamber.

Cells were infected at a multiplicity of infection (MOI) of 50. The inoculum was kept at room temperature (RT) in the 10 min intermediate time between infection of normoxic and anoxic or hypoxic cells. 0.5 hours post infection (h p.i.), cells were washed once with PBS+/+, and medium was exchanged to infection medium containing 100 µg/mL gentamicin (Gibco). 1.5 h p.i. medium was exchanged to infection medium containing 10 µg/mL gentamicin. At indicated times, cells were washed with PBS+/+, lysed with cell lysis buffer (1 % Triton® X 100 (Sigma), 0.1 % SDS (AppliChem), in PBS (Gibco)), plated on LB agar, and incubated ON at 37 °C. Invasive bacteria were quantified 1.5 h p.i., and surviving bacteria at 24 h p.i..

### HIF-1α stabilization

Chemical stabilization of HIF-1α during the gentamicin protection assay was performed by adding 100 µM cobalt chloride (CoCl_2_) (Roth), or 100 µM Dimethyloxalylglycine (DMOG) (Sigma), respectively, to the infection media 1.5 h p.i.. The appropriate concentrations of the chemical stabilizers were previously determined by titration.

### Growth curve

Bacterial growth curves were performed to exclude a direct effect of HIF-1α stabilizing chemicals on bacterial proliferation. Microaerobic overnight culture of STm was diluted 1:100 in infection medium supplemented with 0 µM, 50 µM, 100 µM or 150 µM of CoCl_2_, or DMOG, respectively, in a 96 well plate. Growth was monitored for 24 h by measuring the absorbance at 600 nm while shaking continuously.

### Dual-Luciferase® Reporter Assay

Transfection was performed using Lipofectamine™ LTX Reagenz PLUS™ (Invitrogen) according to manufacturer’s protocol. In brief, HT29-MTX-E12 cells were seeded in T25 flasks (Sarstedt). Next day, per 10^5^ cells, 25 µL Lipofectamine solution (2.5 µL Lipofectamine™ LTX reagent in DMEM + 10 mM HEPES) were combined with 25 µL DNA solution containing hypoxia reporter plasmids (0.5 µL PLUS™ reagent, 100 ng pGL4.74[*hRluc*/TK], and 400 ng pGL4.20[*luc2*/Puro] or pGL4.42[l*uc2P*/HRE/Hygro], respectively, in DMEM + 10 mM HEPES), incubated for 15 min at RT. The solution was added dropwise to the cells and incubated for 24 h. Then, cells were detached and seeded as stated above.

To assess changes in HRE reporter activity upon infection, the Dual-Luciferase® Reporter Assay System (Promega) was applied according to manufacturer’s protocol. Briefly, cells were infected via gentamicin protection assay as previously described. 24 h p.i., cells were washed once with PBS+/+ and lysed in 100 µL passive lysis buffer for 15 min, gently rock shaken. 10 µL lysate was transferred to white 96 well plate. Dispense of assay substrates (50 µL each, 225 µL injection rate) and measurement of luminescence (10 sec) was performed in modular Agilent BioTek Synergy H1 microplate reader. For evaluation, background signal was subtracted from reporter signal. The control signal served as transfection control.

### Extracellular oxygen measurement

For the extracellular oxygen concentration, a gentamicin protection assay as stated above was performed in the OxoDish® OD24 well plate (PreSens, Batch OD-2606-01) containing oxygen sensor spots. Oxygen concentration was measured every 10 min from 1 h prior to infection to 24 h p.i., and subsequently when the plate was handled, using SDR SensorDish® Reader (PreSens Precision Sensing GmbH, Germany).

### Intracellular oxygen measurement

To monitor the intracellular oxygen concentration, HT29 cells were seeded in a 24 well plate, 50 µL reconstituted MitoXpress Intra Nanoparticles (Agilent, MX-300-4) were added for a total volume of 500 µL and incubated overnight. Cells were washed once with pre-warmed infection medium. Then, a gentamicin protection assay was performed as described above. Time-resolved fluorescence (30/30 µs, 70/30 µs, Em/Ex 380nm/670nm) was measured every 10 min for the first 1.5 h, and every 30 min until 24 h p.i. in Tecan Spark (Tecan Trading AG, Switzerland) at 37 °C 5 % CO_2_.

### Immunofluorescence

Cells seeded on cover slips were washed three times with PBS+/+, exposed to atmospheric oxygen for 10 min to allow the folding of GFP, and fixed with 4 % paraformaldehyde (Thermo Scientific) for 30 min at RT, or 4 °C for 1 h. Cells were blocked for 30 min at RT in staining buffer (1 % Triton® X 100, 0.05 % Tween-20 (Roth), 2 % native goat serum (Sigma)). Primary antibody anti-HIF-1α (5 µg/mL) (R&D Systems; MAB19351-100) was added for 3 h at RT. Samples were washed three times with PBS+/+, and stained with DAPI (Sigma) and F(ab’)2-Goat anti-Rabbit IgG (H+L) cross-adsorbed secondary antibody, Alexa Fluor™ 633 (1:1000) (Invitrogen; A21072) for 30 min at RT. Samples were washed again three times with PBS+/+, mounted on a cover slip using mounting media (Invitrogen), and imaged using Axio Imager.Z1m (Zeiss).

### Filament quantification

Filamentous growth of STm [p4889] in HT29-MTX-E12 cells was microscopically quantified under normoxic, hypoxic, and anoxic conditions after 24 h p.i.. For this, a gentamicin protection assay was performed and the samples stained with DAPI. At least 280 bacteria were counted as rods (one bacterium), doublets (2 connected rods) or filaments (>3 connected rods).

### Transcriptional analysis

RNA isolation of infected HT29-MTX-E12 cells was performed with PureLink™ RNA Mini Kit (Invitrogen). From isolated RNA, cDNA was synthesized with High-Capacity cDNA Reverse Transcription Kit (Applied Biosystems) according to manufacturer’s protocol. cDNA was stored at -20 °C. RT-qPCR was performed with BioRad CFX96™ Real-Time thermal cycler (10 min 95 °C; 15 sec 95 °C, 60 sec 60 °C, 40× cycles), using Light Cycler 480 SYBR Green I Master (Roche). Primer: *ACTA2* (housekeeping) (fw: CTATGAGGGCTATGCCTTGCC; rv: GCTCAGCAGTAGTAACGAAGGA), RPL13A (housekeeping) (fw: GCCATCGTGGCTAAACAGGTA; rv: GTTGGTGTTCATCCGCTTGC), *CAMP* (fw: GGCTGGTGAAGCGGTGTAT; rv: TGGGTACAAGATTCCGCAAAAA), *DUOX2* (fw: CTGGGTCCATCGGGCAATC; rv: GTCGGCGTAATTGGCTGGTA).

Relative gene expression was calculated from Ct values using the 2^−ΔΔCt^ method and normalized to mean expression levels of the uninfected control.

### Human IL-8 ELISA

The release of human interleukin 8 (IL-8) in HT29-MTX-E12 cells upon infection was quantified using Human IL-8/CXCL8 DuoSet™ ELISA (R&D Systems). Minor changes to the manufacturers protocol are stated in the following: instead of the recommended volumes, 50 µL of capture antibody, samples, standards, detection antibody, Streptavidin-HRP and substrate solution, as well as 100 µL blocking reagent was applied. Blocking diluent and reagent diluent were prepared using bovine serum albumin (BSA) Fraction V (AppliChem). The supernatant for samples of infected and non-infected cells was transferred to a 96 well plate 24 h p.i. and stored at -20 °C until applying the assay.

### Cytotoxicity assay

The amount of cell death after infection was determined by applying the CyQUANT™ LDH Cytotoxicity Assay Kit (Invitrogen) according to the manufacturer’s protocol. In brief, 50 µL supernatant of infected and non-infected cells was transferred to a 96 well plate 24 h p.i.. Infection medium and a non-infected sample lysed by provided lysis buffer served as the positive controls. 50 µL reaction mixture was added to all samples and controls. After 15 min, the reaction was stopped by adding 50 µL stop solution. The absorbance was measured at 600 nm (background) and 480 nm (read out). For evaluation, the background signal and signal in the blank was subtracted from the samples and positive control. The value of the samples was calculated as a percentage of the positive control.

### Griess assay

The concentration of nitrite was determined using Griess Reagent System (Promega, G2930) according to protocol. In brief, 50 µL of supernatant or standard dilution was added to a flat 96 well plate in duplicates or triplicates, respectively. 50 µL Sulfanilamide solution was added and incubated for 5 to 10 min at RT protected from light. 50 µL NED solution was added and incubated for another 5 to 10 min at RT in the dark. Absorbance at 540 nm was measured as a readout.

### Statistics

Bar plots in this study show the mean value ± SEM. SuperPlots show technical replicates (small symbols) within biological replicates (large symbols), as well as the mean of biological replicates ± SEM. Statistical analysis was performed using GraphPad Prism, version 8.4.3 for Windows, with 2-tailed tests and a confidence interval (CI) of 95 %. The respectively conducted tests, correction, and post-hoc tests are indicated in the figure caption.

## Results

### Oxygen availability regulates *S.* Typhimurium invasiveness and intracellular replication in epithelial cells

Upon ingestion of contaminated food, the intestinal epithelium is the primary site of *Salmonella* infection. We aimed to determine how this initial host-pathogen interaction is shaped by the physiologically limited oxygen supply in the intestine. We infected human colonic HT29-MTX-E12 cell line (HT29 cells) with *Salmonella* Typhimurium SL1344 (STm) and performed a gentamicin protection assay to quantify intracellular bacteria under normoxic (∼21 % O_2_), hypoxic (1 % O_2_) and anoxic (0 % O_2_) conditions. Here we found that a reduction of oxygen resulted in increased invasiveness of STm. Invasion was elevated 1.3-fold under anoxia (Figure 1A) and 1.8-fold under hypoxia (Figure 1B) compared to normoxic conditions. Interestingly, the enhanced capacity of STm to invade host cells under low oxygen concentrations did not transfer to their intracellular survival and replication. At 24 hours post infection (h p.i.) significantly less STm were recovered from infected cells under anoxia (Figure 1C) or under hypoxia (Figure 1D) compared to normoxia, resulting in an even greater difference in intracellular replication of STm (Figure 1EF). We used fluorescence microscopy imaging of HT29 cells infected with dual-reporter STm, constitutively expressing DsRed, which visualized the strong difference in intracellular bacterial load 24 h p.i under normoxia and low oxygen conditions (Figure 1G-I). In contrast to reports of STm cytosolic hyperreplication in other epithelial cell lines (Beuzón et al., 2002; Brumell et al., 2002; Holbert et al., 2024; Knodler et al., 2014), we observed only a small fraction of GFP-expressing STm in HT29 cells, indicating limited cytosolic localization.

**Figure 1:**
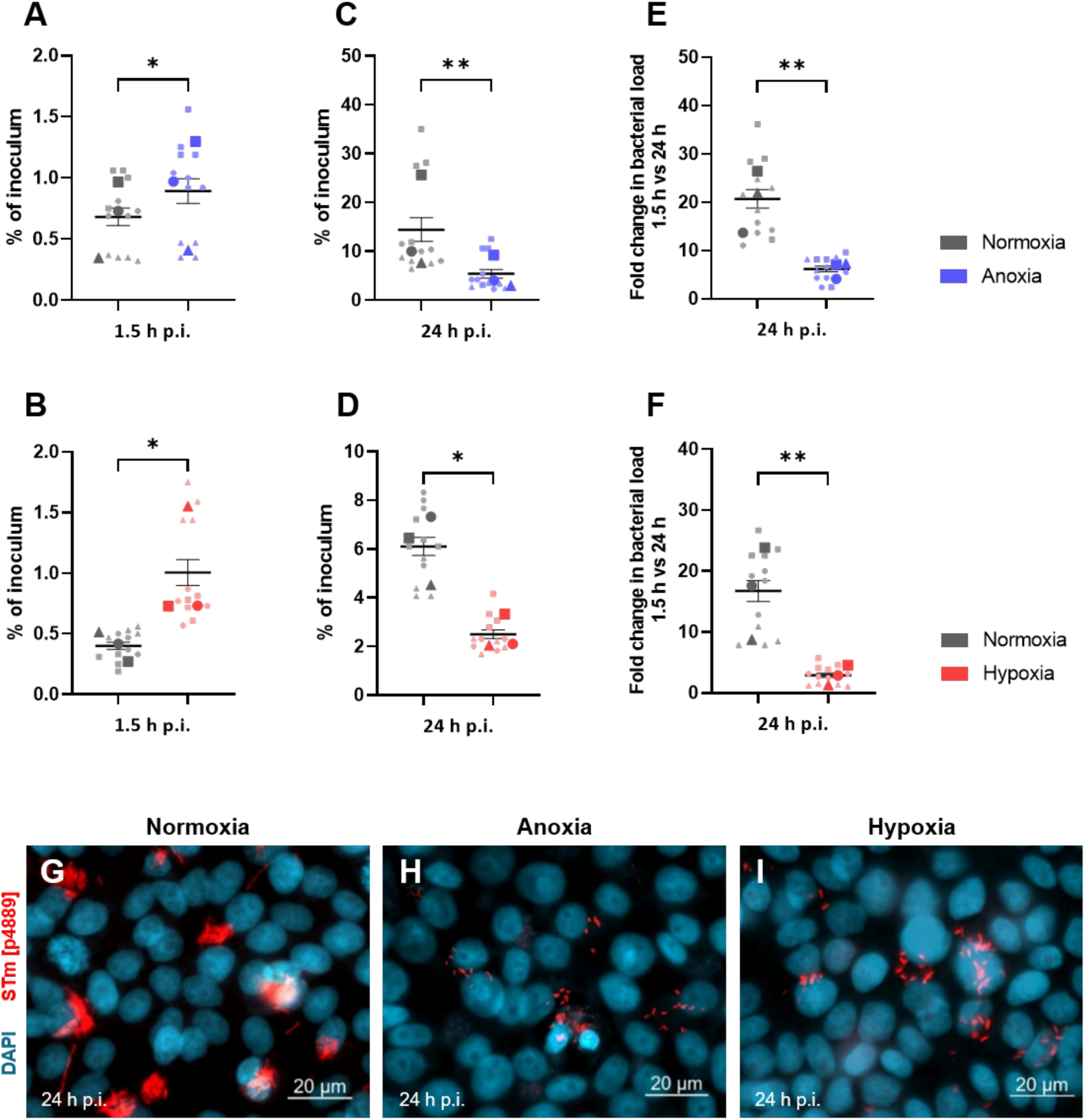
Invasiveness and replication of *Salmonella* in epithelial cells is shaped by oxygen. HT29-MTX-E12 cells were infected with microaerobically cultured STm and incubated for 24 h under normoxia (∼21 % O_2_), anoxia (0 % O_2_), or hypoxia (1 % O_2_) performing a gentamicin protection assay. Quantification of STm bacterial load 1.5 h p.i. **(A, B)**, 24 h p.i. **(C, D)**, and replication ratio **(E, F)** under normoxia (∼21 % O₂) vs. anoxia (0 % O₂) **(A, C, E)** or normoxia (∼21 % O₂) vs. hypoxia (1 % O₂) **(B, D, F)**. SuperPlots from *n* = 3 independent experiments. Statistical analysis: Ratio paired t-test (95 % CI). \**p* < 0.05, \*\**p* < 0.01. **(G-I)** Representative fluorescence microscopy images showing oxygen-dependent intracellular bacterial load of STm [p4889] (DsRed: all STm, GFP: cytosolic STm), in HT29-MTX-E12 cells (DAPI-stained nuclei, blue) at 24 h p.i. under normoxic (∼21 % O₂), anoxic (0 % O₂), and hypoxic (1 % O₂) conditions. Scale bar: 20 µm.

### *S.* Typhimurium infection does not significantly alter extracellular and intracellular oxygen concentration in epithelial cells

Next, we investigated how oxygen concentrations in the culture medium and within HT29 cells relate to the nominal ambient oxygen conditions and whether they change during STm infection. HT29 cells were infected with STm, and extracellular and intracellular oxygen concentrations were monitored over 24 h during a gentamicin protection assay. Under normoxia, in uninfected cells extracellular oxygen concentration began to decline within the first hour due to the respiration of the HT29 cells (Figure 2A). During the initial infection phase, before gentamicin addition (0-0.5 h), infected cultures showed a pronounced decrease in both extracellular and intracellular oxygen concentrations (Figure 2AB: 0-0.5 h). Notably, oxygen consumption rapidly recovered following gentamicin addition, suggesting that extracellular bacteria contributed substantially to this initial depletion.

**Figure 2:**
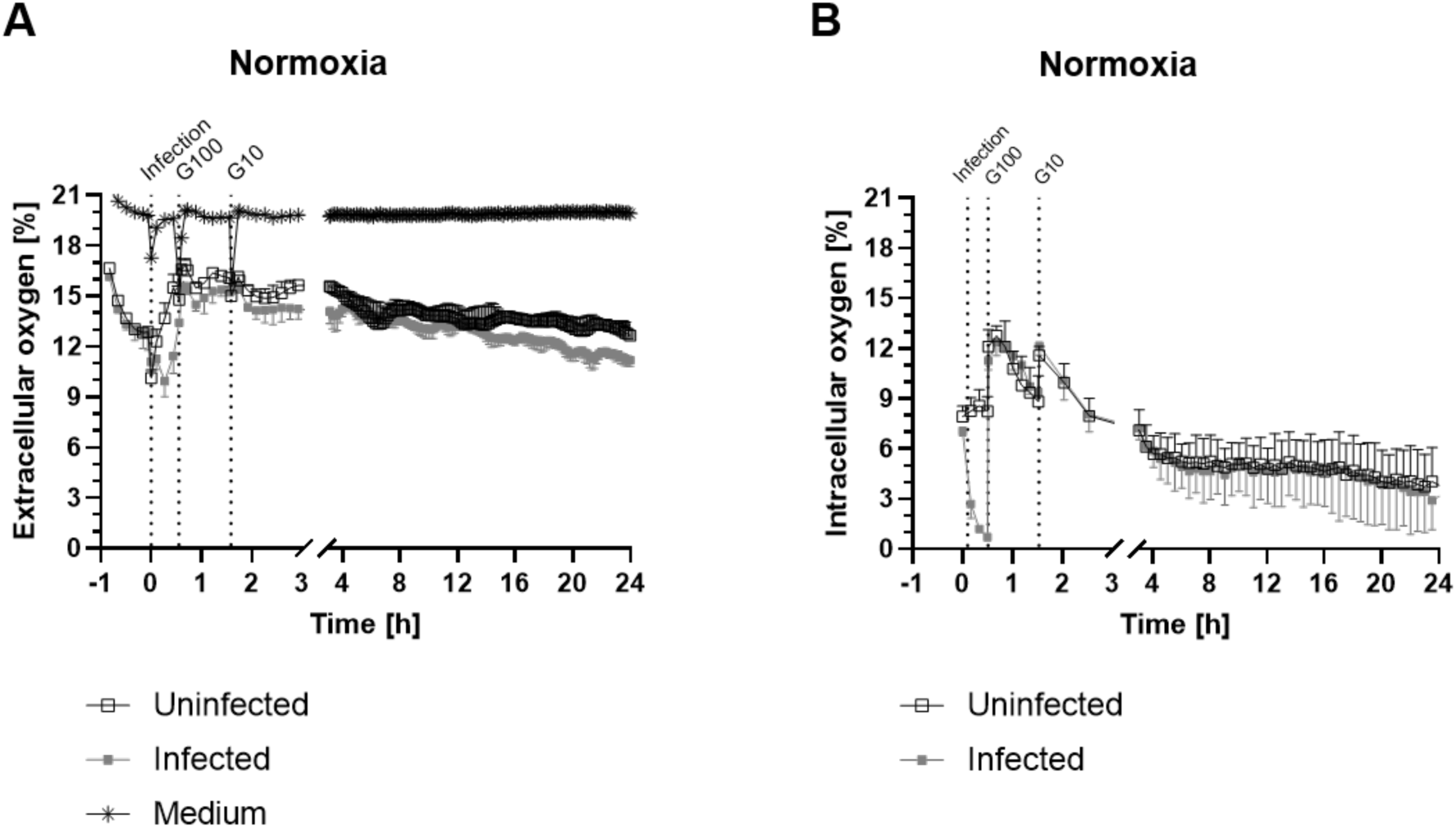
Extracellular and intracellular oxygen concentration in *Salmonella* infected epithelial cells. HT29 cells were infected with STm under normoxia (∼21 % O₂) for 24 h, applying a gentamicin protection assay. Extracellular oxygen concentration **(A)** was measured using Sensor Spots (PreSens), and intracellular oxygen concentration **(B)** was measured using Nanoparticle (Agilent). Dotted lines indicate the time point of infection and medium change to gentamicin containing medium (G100 = 100 µg/mL gentamicin; G10 = 10 µg/mL gentamicin). Representative graphs from *n* = 3 independent experiments.

During the subsequent observation period, extracellular oxygen concentration gradually decreased in both infected and uninfected cultures, with a slightly greater decline in infected cultures (Figure 2A). Intracellular oxygen showed a similar gradual decrease in both groups (Figure 2B). Under hypoxia, extracellular oxygen was rapidly depleted to near-anoxic levels (Supplementary Figure S ***1***).

Following gentamicin treatment, our results indicate that intracellular STm does not significantly alter oxygen dynamics during infection. Overall, the actual oxygen concentration in the system deviates from the configured ambient level, with oxygen depletion primarily driven by host cell respiration.

### HIF-1 affects *S.* Typhimurium infection dynamics in intestinal epithelial cells

Limitation of oxygen alters host cell physiology. The main regulator during hypoxia is the transcription factor hypoxia inducible factor 1 (HIF-1), which is composed of two subunits: the constitutively stable nuclear HIF-1β subunit and the oxygen-sensitive HIF-1α subunit, which is degraded in the presence of oxygen but becomes stabilized under hypoxia, subsequently translocating into the nucleus. Immunostaining in HT29 cells showed nuclear staining of HIF-1α under anoxic, minor signals under hypoxic and no signals under normoxic conditions in the uninfected control (Figure 3A-C). However, upon infection we detected increased stabilization and translocation of HIF-1α into the nucleus, specifically in HT29 cells harboring intracellular STm. Interestingly, this observation was independent of the oxygen availability (Figure 3D-F).

**Figure 3:**
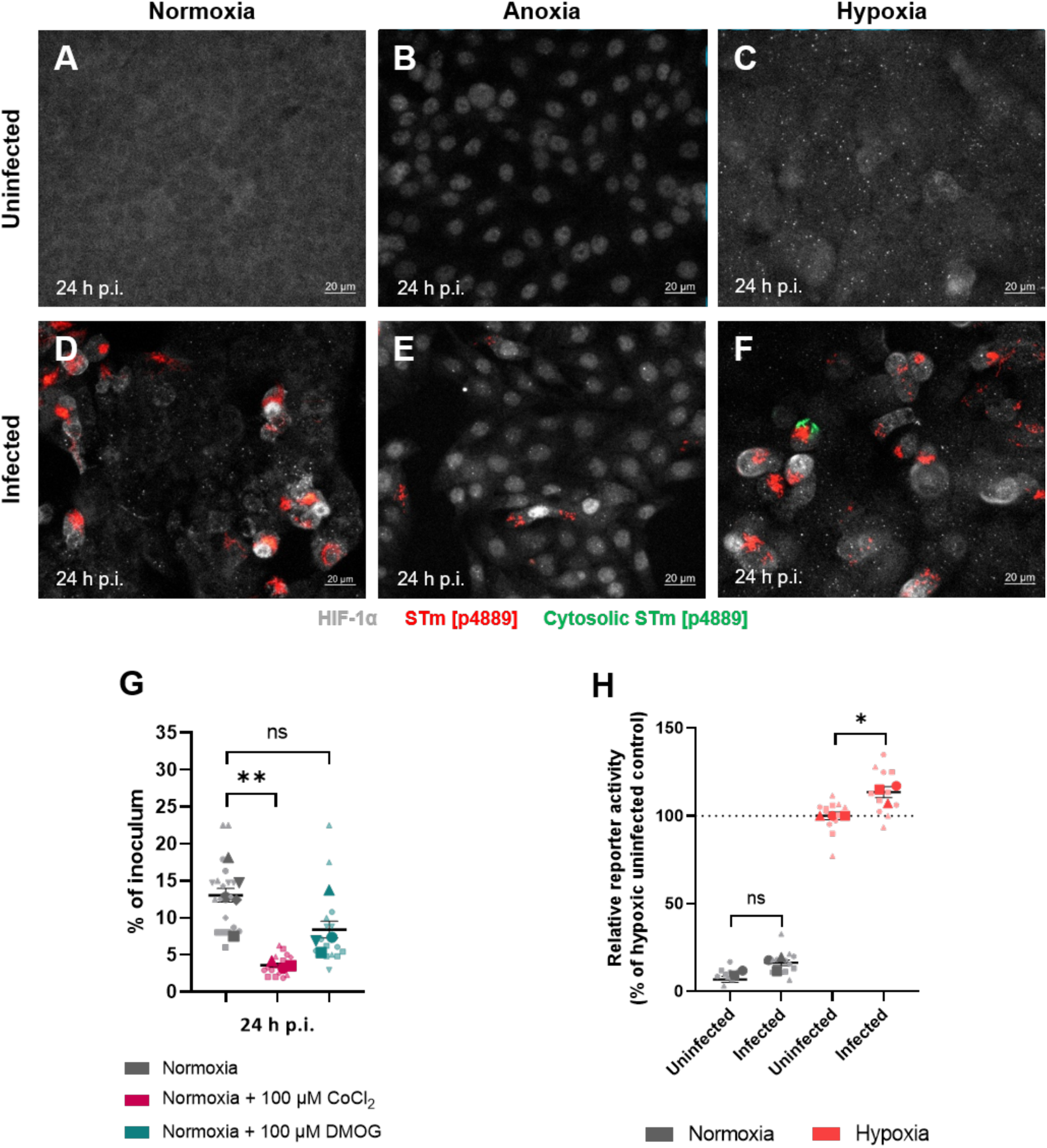
HIF-1 affects *Salmonella* infection dynamics in intestinal epithelial cells. HT29-MTX-E12 cells were infected with microaerobically cultured STm and incubated for 24 h under anoxia (0 % O_2_), hypoxia (1 % O_2_), or normoxia (∼21 % O_2_), performing a gentamicin protection assay. **(A-F)** Representative fluorescence microscopy images showing HIF-1α (white) stabilization and nuclear translocation in HT29-MTX-E12 cells at 24 h p.i. with STm [p4889] (DsRed: all STm, GFP: cytosolic STm). Scale bar: 20 µm. Respective nuclei staining in Supplementary Figure S **8**. **(G)** Bacterial load of STm in HT29-MTX-E12 cells at 24 h p.i. under normoxia (∼21 % O₂) and following treatment with HIF-1α stabilizers: CoCl₂ (100 µM), DMOG (100 µM). SuperPlot from *n* ≥ 3 independent experiments. **(H)** HT29-MTX-E12 cells were transfected with hypoxia reporter plasmids, infected with microaerobically cultured STm and incubated for 24 h under hypoxia (1 % O_2_) or normoxia (∼21 % O_2_). HRE reporter activity was measured by Dual-Luciferase^®^ Reporter Assay in uninfected or STm-infected HT29-MTX-E12 cells. Data represents luminescence of HRE-regulated luciferase reporter as a percentage of the uninfected hypoxic control. SuperPlot from *n* = 3 independent experiments. Statistical analysis: Mixed-effects analysis (G) or Repeated Measures ANOVA (H) with Sidak’s multiple comparison test (95 % CI). ns = not significant, \**p* < 0.05, **p < 0.01.

To test whether HIF-1 plays a role in limiting bacterial survival and replication we treated HT29 cells with the HIF-1α stabilizers cobalt chloride (CoCl_2_), or dimethyloxalylglycine (DMOG) at concentration non-toxic for HT29 cells (Supplementary Figure S **2**), and not influential on STm growth itself (Supplementary Figure S **3**). Under normoxic conditions, HIF-1α is located in the cytoplasm and hydroxylated by a prolyl hydroxylase (PHD), marking it for the von-Hippel-Lindau protein (pVHL) for subsequent ubiquitination and proteasomal degradation (Baik & Jain, 2020). CoCl_2_ is an iron chelator which sequesters Fe^2+^, the PHD co-factor, whereas DMOG is a competitor for α-ketoglutarate, the substrate that the PHD utilizes for HIF-1α hydroxylation, thus both inhibiting its canonical degradation. As these substances can affect bacterial invasion, they were added at 1.5 h p.i.. Intracellular bacterial load and replication were significantly reduced in cells treated with CoCl_2_ (Figure 3G) under normoxia similar to our experiments under hypoxia and anoxia (Figure 1C-F). Treatment with DMOG did not result in a significant reduction of intracellular bacteria (Figure 3G). Both chemicals were able to stabilize HIF-1α, although the stabilizing effect of CoCl_2_ was stronger (Supplementary Figure S **4**)**Error! Reference source not found.**. This data suggests a potential involvement of HIF-1 in the regulation of intracellular bacterial control.

HIF-1 is not only responsible for adaption of cells to oxygen limitation but regulates several cellular immune responses. Thus, we next asked whether STm infection altered HRE-dependent transcriptional activity under normoxia and hypoxia. For this, we transfected HT29 cells with a hypoxia reporter plasmid pGL4.42[*luc2P*/HRE/Hygro], which contains four copies of hypoxia responsive elements in the promotor for a firefly luciferase. Thus, luciferase expression and emitted luminescence reflect HRE-dependent transcriptional activity. As expected, HRE reporter activity is lower under normoxia than under hypoxia (Figure 3H). Upon infection, HRE-dependent reporter activity increased significantly under hypoxia, confirming the data obtained with HIF-1α immunostainings. Interestingly, the difference in HIF-1 activity increase due to infection is only small both under hypoxic as well as normoxic conditions.

### Intracellular *S.* Typhimurium phenotype is influenced by oxygen availability

Fluorescence microscopy analysis of STm-infected HT29 cells at 24 hours post-infection revealed that oxygen availability affects both the number and morphology of intracellular bacteria (Figure 4). During epithelial infection under normoxic conditions after extended infection times of ∼ 24 h p.i., STm predominantly exhibits a filamentous phenotype, characterized by chains of incompletely divided bacteria (Henry et al., 2005; Martínez-Moya et al., 1998). In contrast, under anoxic conditions, filamentation is largely absent, and bacteria are predominantly observed as individual rod-shaped cells (Figure 4AD). Although rod-shaped bacteria remain the dominant form under hypoxia (Figure 4BE), a modest increase to just 1 % oxygen is sufficient to disrupt normal cell division, leading to a measurable rise in the proportion of doublets and, occasionally, filamentous structures. These findings demonstrate that oxygen acts as a key environmental factor regulating STm morphology during intracellular infection, with even low levels of oxygen promoting aberrant cell division and filamentation.

**Figure 4:**
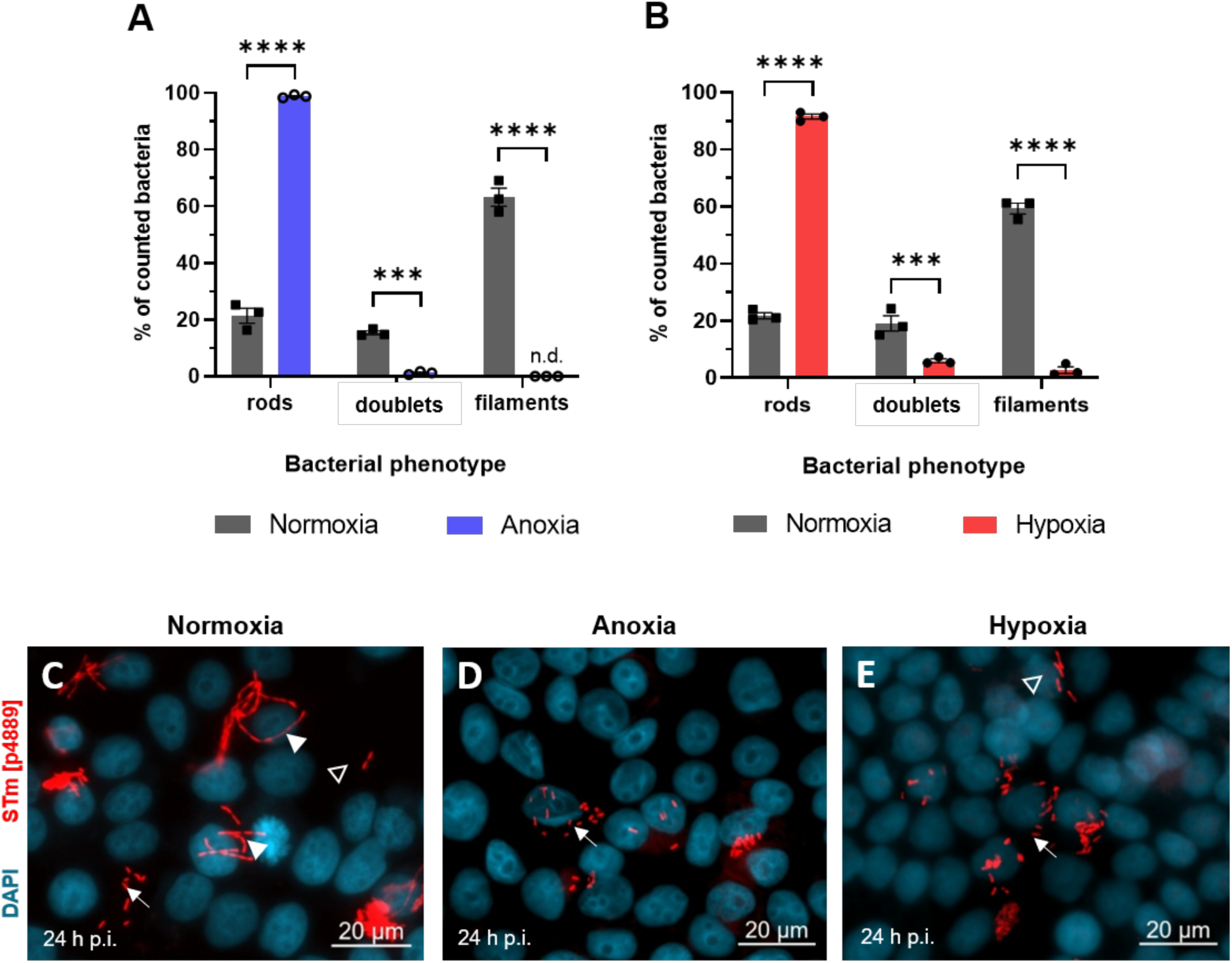
Intracellular *Salmonella* phenotype is influenced by oxygen availability. HT29-MTX-E12 cells were infected with microaerobically cultured STm and incubated for 24 h under normoxia (∼21 % O_2_), anoxia (0 % O_2_), or hypoxia (1 % O_2_) performing a gentamicin protection assay. Quantification of intracellular bacterial phenotypes under normoxia (∼21 % O₂) and anoxia (0 % O₂) **(A)**, or hypoxia (1 % O₂) **(B)** in HT29-MTX-E12 cells 24 h p.i.. Data shown are from *n* = 3 independent experiments (*n* ≥ 280 bacteria per experiment). n.d. = not detected. Statistical analysis: Two-way ANOVA with Sidak’s multiple comparisons test (95 % CI). \*\*\**p* < 0.001, \*\*\*\**p* < 0.0001. **(C-E)** Representative fluorescence microscopy images of STm [p4889] (DsRed: all STm, GFP: cytosolic STm) in HT29-MTX-E12 cells (DAPI-stained nuclei, blue). Arrows indicate rods; hollow arrow heads indicate bacterial doublets; filled arrow heads indicate bacterial filaments. Scale bar: 20 µm.

### *S.* Typhimurium induces ROS and RNS production in host cells

Host recognition of intracellular bacteria triggers an antimicrobial response in order to eliminate the pathogen. Activation of pro-inflammatory signaling pathways such as the NF-κB pathway leads to the production of reactive oxygen species (ROS), as well as the induction of inducible nitric oxide synthase (iNOS). iNOS generates nitric oxide (NO), a reactive nitrogen species (RNS) which, together with ROS, are radicals with antimicrobial properties (Chakraborty et al., 2020; O’Mara et al., 2026; Vazquez-Torres et al., 2000). To determine whether oxygen availability modulates this antimicrobial host response, we analyzed the expression of ROS-producing enzymes and measured RNS levels via Griess assay (Figure 5**Error! Reference source not found.**). Infection with STm significantly increased the expression of *DUOX2* (encoding hydrogen peroxide generating dual oxidase 2) under normoxic and anoxic conditions (Figure 5A). The increase of *DUOX2* expression following STm infection was ∼10 fold higher under normoxia compared to anoxia. Notably, basal expression levels in uninfected samples were ∼10 fold higher under anoxia vs normoxia (Supplementary Figure S **5**), resulting in comparable levels of total transcription of *DUOX2* upon infection in both oxygen conditions. STm infection failed to elicit a significant increase in nitrite levels under normoxia (Figure 5B). In contrast, STm infection under anoxic conditions resulted in a marked elevation in nitrite levels, with the response being further enhanced when cells were infected with STm pre-cultured anaerobically. These findings demonstrate that low oxygen concentration not only primes STm for enhanced invasion but also distinctly activates host antimicrobial defenses, highlighting the critical role for oxygen in shaping host-pathogen dynamics.

**Figure 5:**
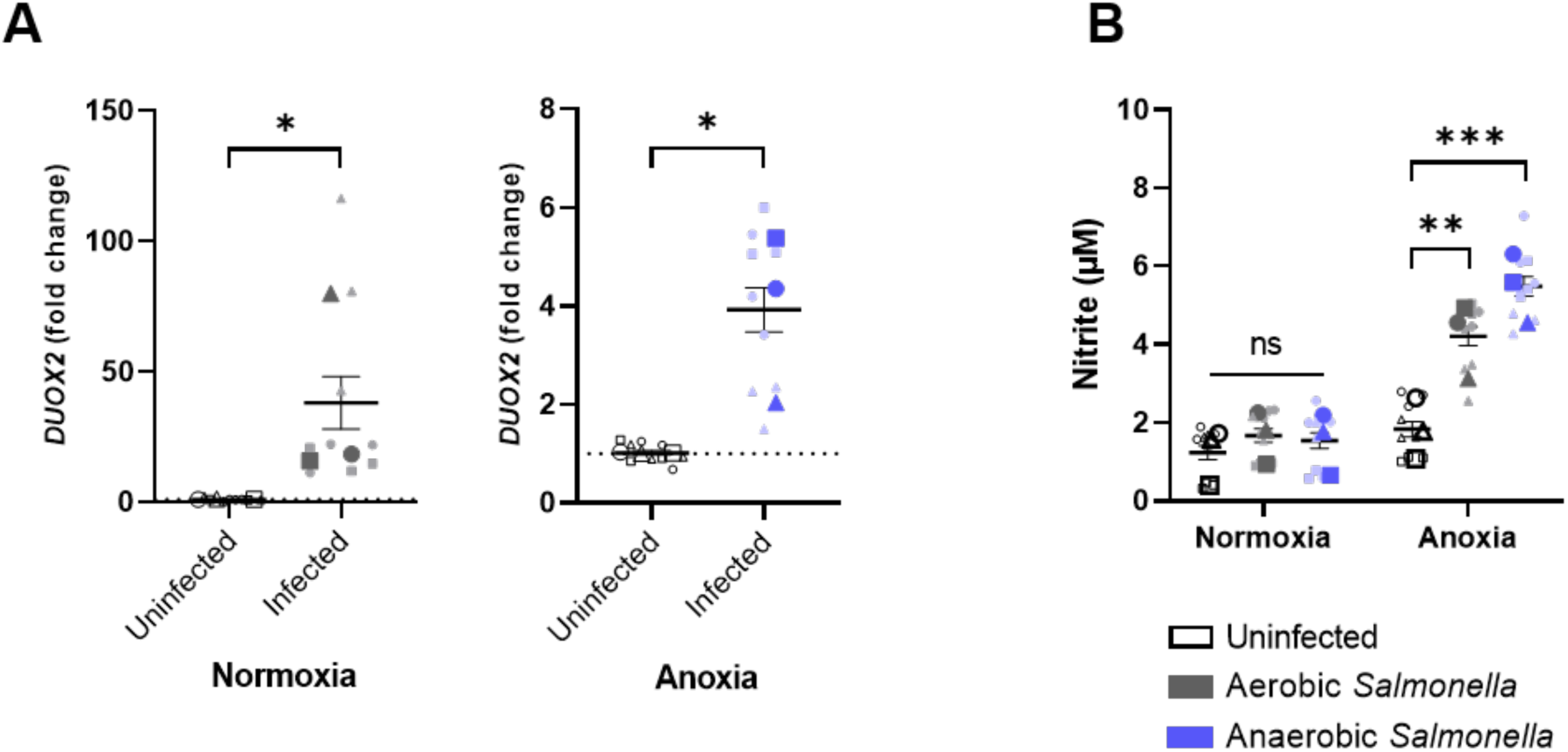
*Salmonella*-triggered induction of reactive oxygen and nitrogen species varies with oxygen availability. HT29-MTX-E12 cells were mock-infected or infected with aerobically or anaerobically cultured STm and incubated for 24 h under normoxia (∼21 % O_2_) or anoxia (0 % O_2_). **(A)** ROS producing enzyme *DUOX2* was quantified via RT-qPCR analysis and expression level normalized to the respective uninfected control. SuperPlots from *n* = 3 independent experiments. **(B)** Nitrite levels in supernatants of cells were determined applying a Griess assay. SuperPlot from *n* = 3 independent experiments. Statistical analysis: Ratio paired t-test (A) and Repeated Measures ANOVA with Sidak’s multiple comparisons test (B) (95 % CI). \**p* < 0.05, \*\**p* < 0.01, \*\*\**p* < 0.001.

We also quantified IL-8 secretion by HT29 cells, a chemokine transcriptionally upregulated by HIF-1 (Huang et al., 2024). As expected, IL-8 secretion increased following infection. However, levels were significantly reduced under low oxygen conditions. This reduction is likely attributable to the lower bacterial burden observed in these conditions rather than by differences in HIF-1 activity (Supplementary Figure S **6Error! Reference source not found.**).

## Discussion

Oxygen tension shapes the course of *Salmonella* infection of intestinal epithelial cells in three distinct ways. Relative to atmospheric oxygen, both hypoxia and anoxia increased bacterial invasion, markedly reduced intracellular survival and replication, and changed the morphology of the intracellular bacteria.

Compared with normoxic conditions, both hypoxia and anoxia resulted in enhanced bacterial invasion but markedly reduced intracellular bacterial replication and survival. These findings reveal that oxygen limitation promotes bacterial entry into host cells while simultaneously creating a less permissive environment for intracellular bacterial proliferation. This is consistent with previous studies, which demonstrate an enhanced expression of invasion-relevant SPI-1 genes by *Salmonella*, a process shown to be mediated by post-translational deactivation of the repressor HilE (Walter et al., 2025) or increased activity of the transcriptional regulator LoiA (Jiang et al., 2019). However, it cannot be excluded that hypoxia-induced alterations in host cell physiology also contribute to enhanced bacterial uptake.

Once internalized, *Salmonella* encounters a host cell environment that is less favorable for survival and replication under oxygen-limiting conditions. We ruled out increased host cell death as a primary driver of reduced bacterial burden, as cytotoxicity assays revealed only minimal differences between oxygen conditions (Supplementary Figure S **7**). In the intestine, *Salmonella* encounters an oxygen-deprived environment. Thus, it is crucial for the pathogen to adapt metabolically. While aerobic respiration yields the highest energy output, the pathogen is able to switch to anaerobic respiration when oxygen is absent and is even capable of shaping the host environment to produce alternative electron acceptors (Rivera-Chávez & Bäumler, 2015; Shelton et al., 2022; Yoo et al., 2024). The simple absence of oxygen as an efficient electron acceptor could partially explain the reduced bacterial replication under hypoxia and anoxia. Our data show that STm does not significantly deplete intracellular oxygen during normoxic infection, unlike *Staphylococcus aureus*, which induces and maintains intracellular hypoxia (Mergani et al., 2023). Thus, metabolic constraints alone cannot fully explain the reduced replication. Instead, we propose that anaerobic adaptation reprograms STm virulence expression, which in turn amplifies host immune recognition and restricts bacterial survival. Fnr and ArcA are two global regulators that coordinate the metabolic shift to anaerobic respiration while simultaneously modulating virulence gene expression (Evans et al., 2011; Fink et al., 2007). Under low oxygen, Fnr upregulates *fis*, flagellar genes, and biofilm-associated factors, while ArcA induces SPI-1, SPI-2, and SPI-3 loci, as well as flagellin (Behera et al., 2020; Constantinidou et al., 2006; Evans et al., 2011; Fink et al., 2007; Nikhil et al., 2022; Priyadarsini et al., 2024; Wang et al., 2018). The resulting increased expression of virulence factors and bacterial surface structures, combined with increased bacterial invasion, may enhance pathogen recognition by pattern recognition receptors (PRRs). PRR activation triggers a strong NF-κB-dependent inflammatory host response, including ROS and RNS production, antimicrobials known to contribute to intracellular control in *Salmonella* infection (Henard & Vázquez-Torres, 2011; Rhen, 2019). This is supported by our data showing NO production in response to infection under anoxia. Additionally, anaerobically cultured and thus adapted STm induced even more NO than the aerobically cultured pathogen. This aligns with established literature showing that hypoxia stabilizes and potentiates NF-κB signaling, thereby amplifying downstream antimicrobial outputs (Taylor & Colgan, 2017). Noteworthy, expression of *DUOX2* was elevated under both normoxic and anoxic conditions, but to different extents. This highlights that oxygen availability can differentially activate distinct pathways on both the bacterial and host sides, resulting in divergent outcomes and bacterial burdens.

HIF-1 is the global regulator for host cell adaption to oxygen limitation. Beyond metabolic and physiological adaptations, HIF-1 also regulates genes involved in pathophysiological adaptation and immune responses (Jantsch et al., 2011; Taylor & Colgan, 2017). NF-κB can directly upregulate *HIF1A* expression (Rius et al., 2008; Van Uden et al., 2008) and HIF-1 has been linked to iNOS induction (Davanzo et al., 2026; Peyssonnaux et al., 2005; Robrahn et al., 2022). Thus, under oxygen-limiting conditions, where basal HIF-1 activity is already elevated, infection may further amplify the NO production. The functional role of HIF-1 during *STm* infection remains controversial. While some studies propose that HIF-1 promotes bacterial clearance by enhancing xenophagy (Dowdell et al., 2022) or bactericidal compounds (Peyssonnaux et al., 2005), others report HIF-1 activation during infection without measurable effects on intracellular bacterial survival (Robrahn et al., 2022). We observed HIF-1α stabilization and transcriptional activity of HIF-1 in infected cells under both normoxic and oxygen-limited conditions, indicating that infection alone is sufficient to activate HIF-1 signaling. Our oxygen measurement contradicts the hypothesis that STm creates an oxygen-deprived intracellular milieu which enables HIF-1α accumulation. However, previous work has shown that STm secreted siderophore salmochelin is capable of stabilizing HIF-1α. By chelating iron, a crucial co-factor for PHD, it interferes with HIF-1α degradation (Hartmann et al., 2008). Notably, the magnitude of infection-induced HIF-1 activation differs only marginally between oxygen conditions, suggesting that HIF-1 transcriptional regulation alone is not the primary driver of reduced bacterial load.

To test whether HIF-1 activation alone is sufficient to reproduce the observed phenotype under low oxygen tension, we chemically stabilized HIF-1α using CoCl₂ and DMOG. While DMOG treatment resulted in only a modest, non-significant reduction in intracellular bacterial load, CoCl₂ robustly reduced intracellular bacterial burden. The different outcomes observed for DMOG and CoCl₂ may stem from their distinct mechanisms of action. DMOG serves as a competitor for α-ketoglutarate, the substrate used by PHD to hydroxylate HIF-1α, targeting it for degradation. CoCl₂, in turn, stabilizes HIF-1α by chelating iron (Fe^2+^), similar to salmochelin. Although both compounds stabilize HIF-1α the effect was more pronounced when treated with CoCl_2_, correlating with the more significant decrease in bacterial load. Notably, studies revealing the transcriptional profile of cells treated with hypoxic mimetic compounds indicate that treatment with CoCl_2_ closely mirrors the physiological phenotype under hypoxia (Xia et al., 2009). In contrast, DMOG treatment was found to differentially induce key hypoxia-related genes and to significantly alter cellular metabolism (Imran Khan, 2022; Roger et al., 2026). These findings indicate that CoCl_2_ treatment more closely mimics hypoxic conditions. While HIF-1α stabilization contributes to bacterial control, the full hypoxia-dependent restriction of STm replication likely requires a coordinated transcriptional program shaped by both HIF-1 and hypoxia-specific host factors. Of note, it was also found that the signaling pathway stabilizing HIF-1α, such as through PRRs or hypoxia, leads to differential expression of HIF-1 target genes (Isagawa et al., 2025; Jantsch et al., 2011), which might provide a possible explanation for divergent findings regarding the role of HIF in bacterial clearance.

Beyond host responses, oxygen availability also shapes bacterial morphology. Under normoxia - but not under hypoxia - STm frequently underwent filamentation, a stress response characterized by incomplete cell division and formation of bacterial filamentous chains. Filamentation has been shown to be advantageous for avoiding recognition by phagocytes and increasing tolerance towards antimicrobials and environmental stresses (Horvath et al., 2011; Justice et al., 2008). In STm, filamentation was observed as a response to various stress conditions like cold stress (Mattick et al., 2003), osmotic stress (Lensmire et al., 2018), acidic stress (Lyu et al., 2025), or oxidative stress (Rosenberger et al., 2004; Rosenberger & Finlay, 2002). Intracellularly, STm encounters host defense mechanisms, such as ROS and RNS (den Hartog et al., 2016; Kansakar et al., 2025; Song et al., 2025). Filamentation is typically triggered by the SOS response, where DNA damage upregulates *sulA*, an inhibitor of the division protein FtsZ. Our data add oxygen availability to that list and, in this system, place it upstream of the remaining triggers: under anoxia filamentation was not detected at all, and a rise to only 1 % O₂ was sufficient to produce a measurable increase in doublets with occasional filaments. ROS-induced stress has been shown to trigger filamentous growth, whereas nitrosative stress did not (Humphrey et al., 2011; Rosenberger & Finlay, 2002). This aligns with our observation that under oxygen limitation NO is produced, however, filamentation is not detected. Noteworthy, we found increased expression of ROS-producing enzymes, not only under normoxic conditions, indicating that other factors contribute to filamentation under normoxia. Rosenberger et al. have shown that other host-derived antimicrobial molecules such as murine cathelicidin-related antimicrobial peptide (CRAMP) act on the bacterial phenotype (Rosenberger et al., 2004). However, neither in the staining for the human orthologue nor gene expression analysis revealed production of the antimicrobial peptide in any of our tested conditions, suggesting an alternative factor triggers the phenotype. Likely, in the presence of oxygen, STm encounters an intracellular stressor or antimicrobial factor, distinct from ROS or CAMP, that induces filamentous growth.

Finally, we observed reduced IL-8 secretion under hypoxic and anoxic conditions compared to normoxic conditions, despite HIF-1 being a known positive regulator of IL-8 expression (Antonelli et al., 2021; Huang et al., 2024). While we observed HIF-1 induction to similar levels due to infection under both normoxic and hypoxic/anoxic conditions, the substantially lower intracellular bacterial burden under oxygen limitation and subsequent lower PAMP activation might result in diminished inflammatory chemokine production.

Taken together, our data demonstrate that oxygen availability shapes *Salmonella* intracellular phenotype and infection dynamics: low oxygen levels promote bacterial invasion, while simultaneously restricting intracellular survival and replication via amplified host immune responses and HIF-1-involved antimicrobial pathways. These findings underscore the critical importance of employing physiological oxygen gradients *in vitro* to accurately model host-pathogen interactions in the gut.

## Acknowledgements

Maria Hänel and Adwoa A. Sey were supported by the Hannover Biomedical Research School (HBRS) and the Center for Infection Biology (ZIB). The authors thank Roman Gerlach for critical comments on the manuscript.

## Author contributions

CRediT: Maria Hänel: Conceptualization, Formal analysis, Investigation, Methodology, Validation, Visualization, Writing – original draft, Writing – review & editing; Adwoa A. Sey: Investigation, Methodology, Validation, Writing – review & editing; Marita Meurer: Formal analysis, Investigation, Methodology, Resources, Supervision, Validation, Writing – review & editing; Simone Lipinski: Formal analysis, Investigation, Methodology, Resources, Supervision, Validation, Writing – review & editing; Katrin Künnemann: Investigation, Methodology, Writing – review & editing; Nicoletta Schwermann: Investigation, Methodology, Writing – review & editing; Michael Hensel: Resources, Writing – review & editing; Matthias Lochner: Funding acquisition, Conceptualization, Project administration, Resources, Supervision, Validation, Writing – review & editing; Maren von Köckritz-Blickwede: Funding acquisition, Conceptualization, Project administration, Resources, Supervision, Validation, Writing – review & editing; Guntram A. Grassl: Funding acquisition, Conceptualization, Project administration, Resources, Supervision, Validation, Writing – original draft, Writing – review & editing.

## Declaration of Generative AI Use

Generative AI (Claude Science) was employed during the preparation of this manuscript to assist with language refinement and clarity. All suggestions generated by the AI were carefully reviewed and evaluated by the authors, who retain full responsibility for the final content and accuracy.

## Data Availability Statement

Raw data can be accessed on Figshare: doi.org/10.6084/m9.figshare.35399971

## Supplementary information

**Supplementary Figure S 1:**
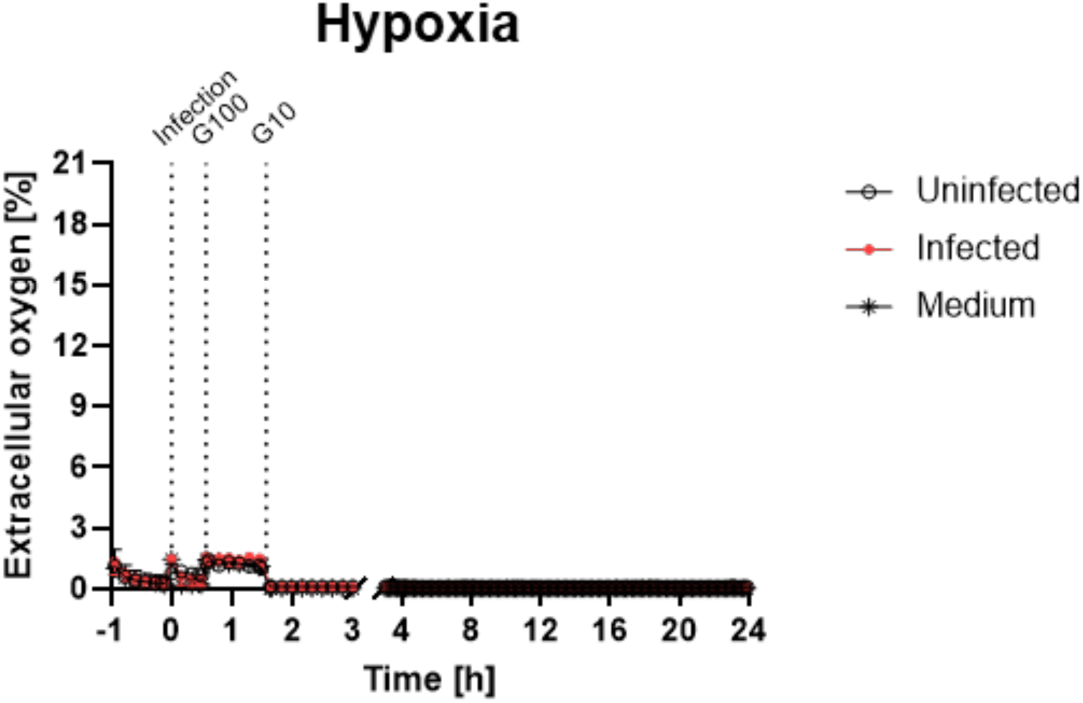
Extracellular oxygen concentration under hypoxia in *Salmonella* infected epithelial cells. HT29 cells were infected with STm under hypoxia (1 % O₂) for 24 h, applying a gentamicin protection assay. Extracellular oxygen concentration was measured using Sensor Spots (PreSens). Dotted lines indicate the time point of infection and medium change to gentamicin containing medium (G100 = 100 µg/mL gentamicin; G10 = 10 µg/mL gentamicin). Representative graph from *n* = 3 independent experiments.

**Supplementary Figure S 2:**
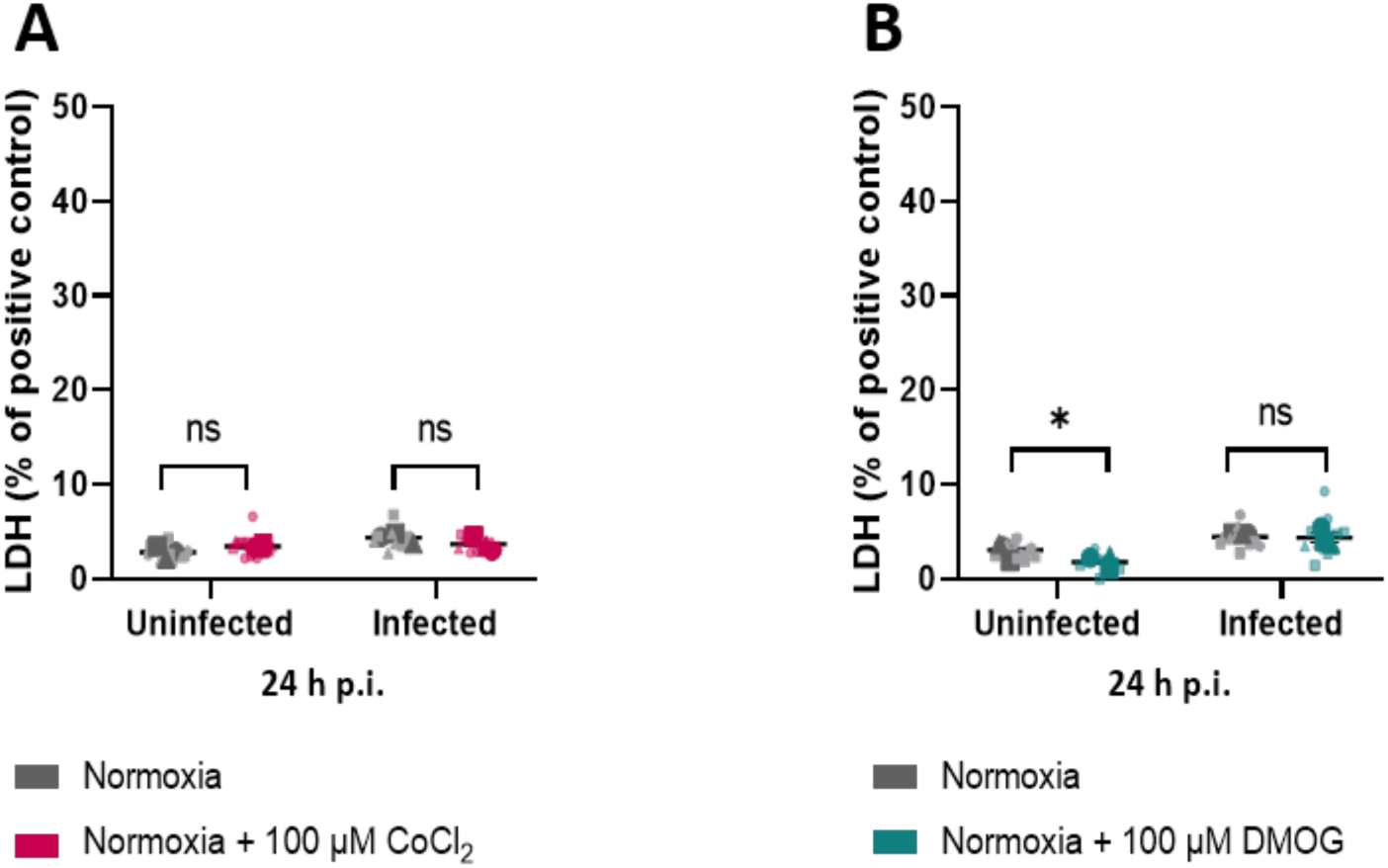
Cell death in *Salmonella*-infected HT29 cells treated with HIF-1α stabilizers. LDH release (cytotoxicity assay) in HT29-MTX-E12 cells, uninfected or STm-infected at 24 h p.i. under normoxia (∼21 % O₂), untreated or treated with 100 µM CoCl_2_ **(A)** or 100 µM DMOG **(B).** Data shown are from *n* = 3 independent experiments. Statistical analysis: Repeated Measures ANOVA with Sidak’s multiple comparisons test (95 % CI). ns = not significant, *p < 0.05.

**Supplementary Figure S 3:**
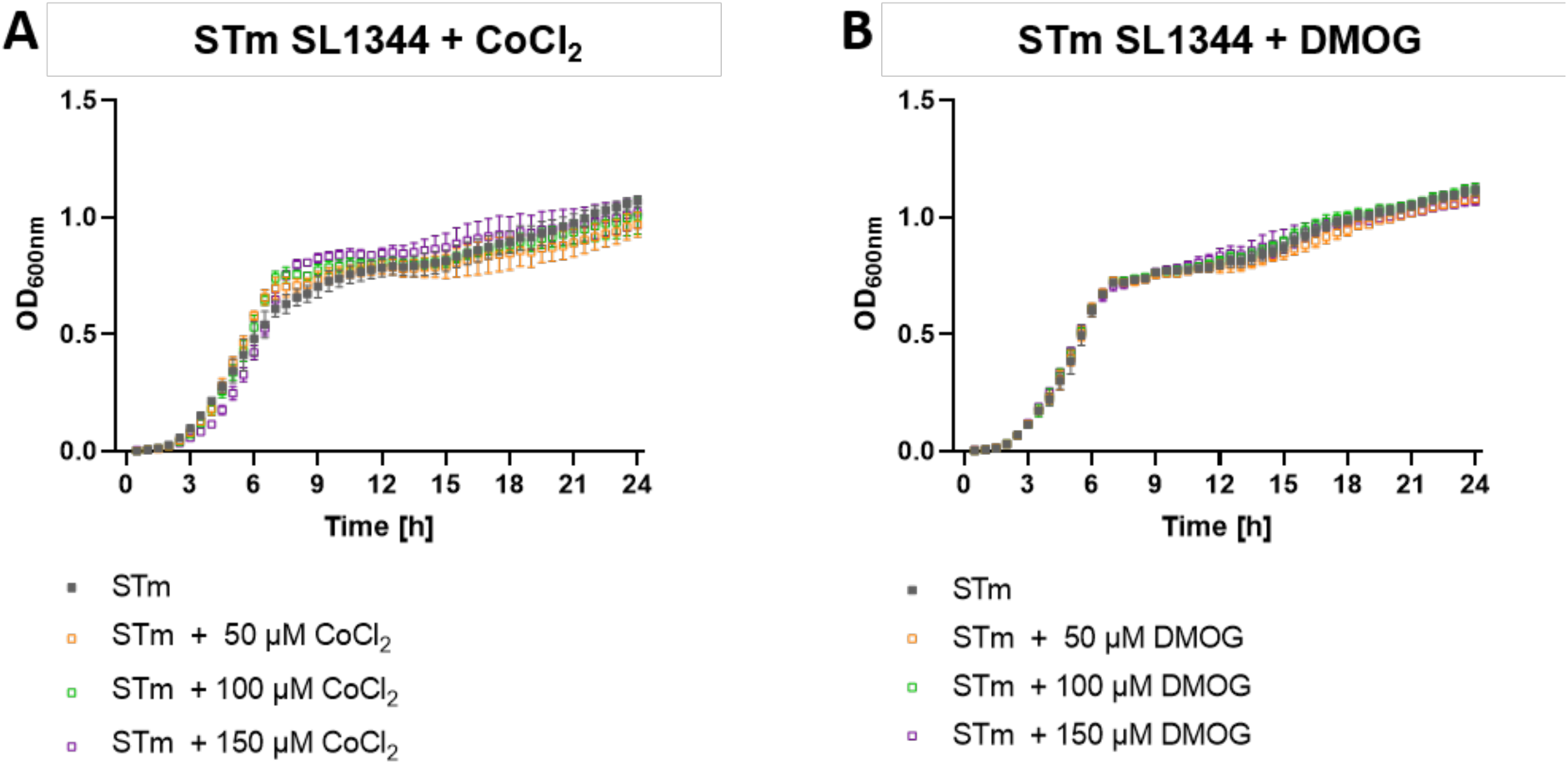
Growth curves of *Salmonella* with chemical stabilizers of HIF-1α. Growth of STm was measured over 24 hours untreated, or treated with 50 µM, 100 µM, and 150 µM CoCl_2_ **(A**) or 50 µM, 100 µM, and 150 µM DMOG **(B).**

**Supplementary Figure S 4:**
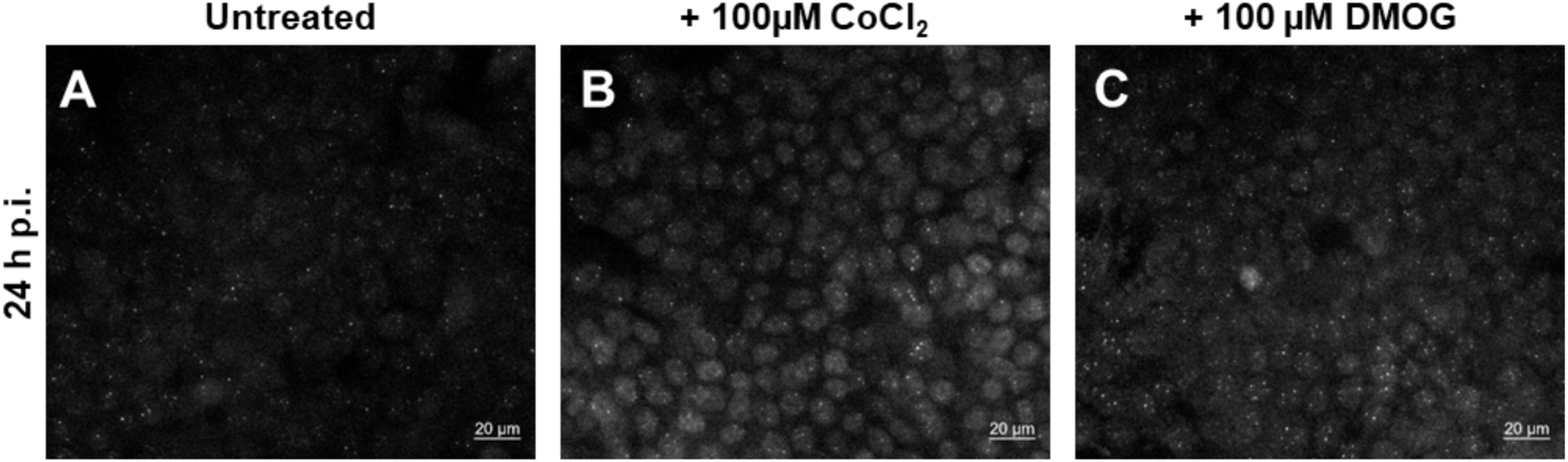
Chemical HIF-1α stabilization in HT29 cells. Representative fluorescence microscopy images showing HIF-1α (white) stabilization and nuclear translocation in HT29-MTX-E12 cells at 24 h p.i. under normoxia untreated **(A**), and treated with 100 µM CoCl_2_ **(B)** or 100 µM DMOG **(C)**. Scale bar: 20 µm.

**Supplementary Figure S 5:**
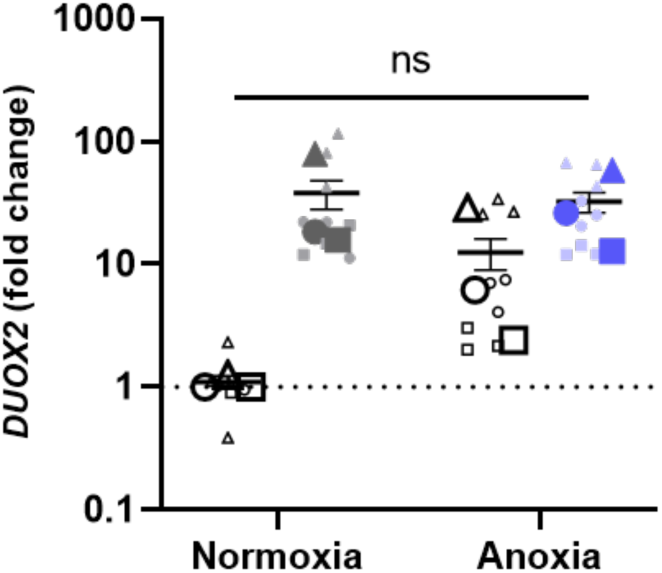
Oxygen-dependent *DUOX2* expression in HT29 cells. HT29-MTX-E12 cells were mock-infected or infected with aerobically cultured STm and incubated for 24 h under normoxia (∼21 % O_2_) or anoxia (0 % O_2_). ROS producing enzyme *DUOX2* was quantified via RT-qPCR analysis and expression level normalized to the normoxic uninfected control. SuperPlot from *n* = 3 independent experiments. Statistical analysis: Repeated Measures ANOVA with Sidak’s multiple comparisons test. (95 % CI). ns = not significant.

**Supplementary Figure S 6:**
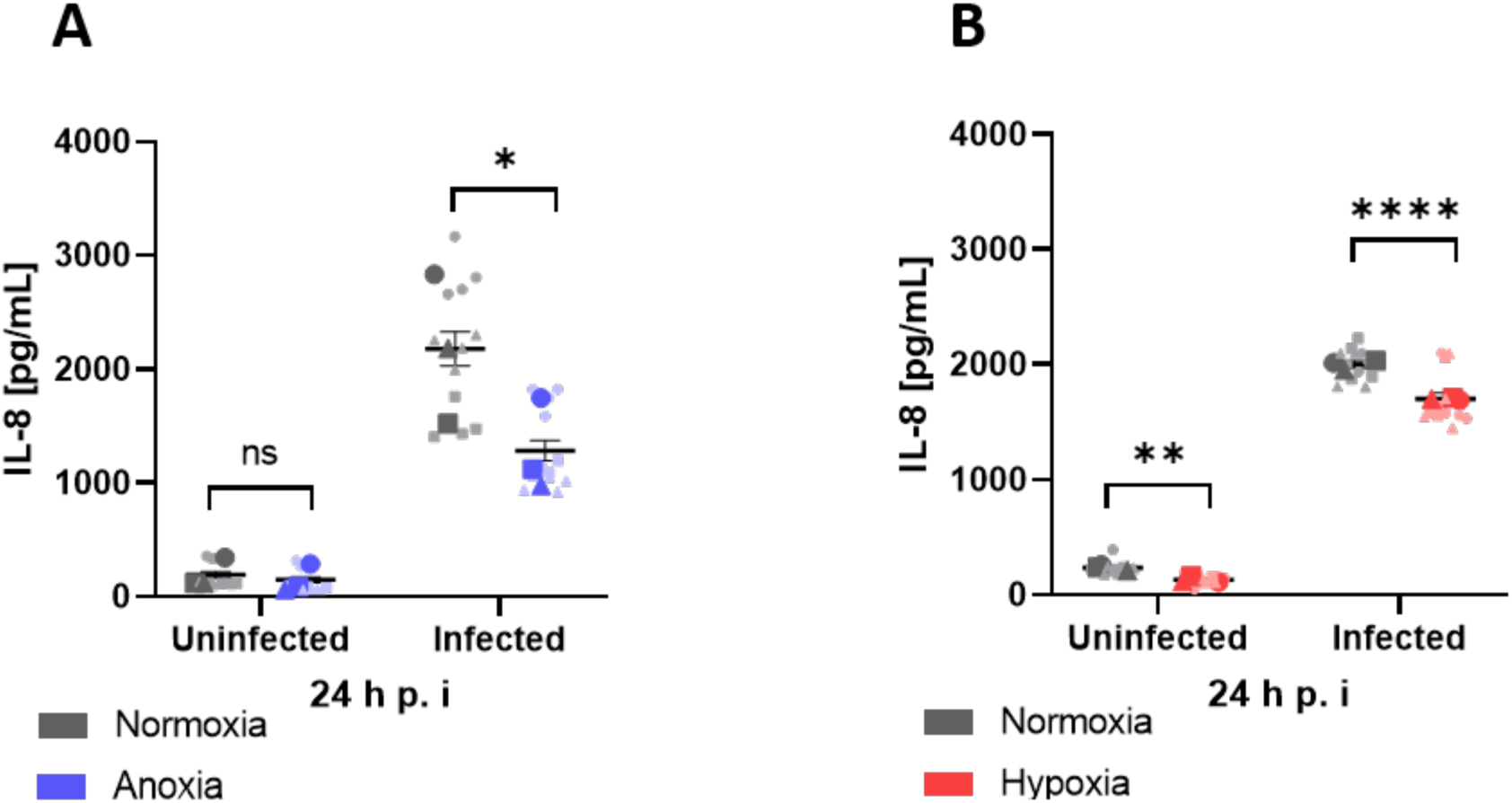
Oxygen-dependent IL-8 release in *Salmonella*-infected HT29 cells. IL-8 cytokine release (ELISA) of HT29-MTX-E12 cells in uninfected or STm-infected at 24 h p.i. under normoxia (∼21 % O₂) vs. anoxia (0 % O₂) **(A),** and normoxia (∼21 % O₂) vs. hypoxia (1 % O₂) **(B)**. Data shown are from *n* = 3 independent experiments. Statistical analysis: Repeated Measures ANOVA with Sidak’s multiple comparisons test (95 % CI). ns = not significant, *p < 0.05.

**Supplementary Figure S 7:**
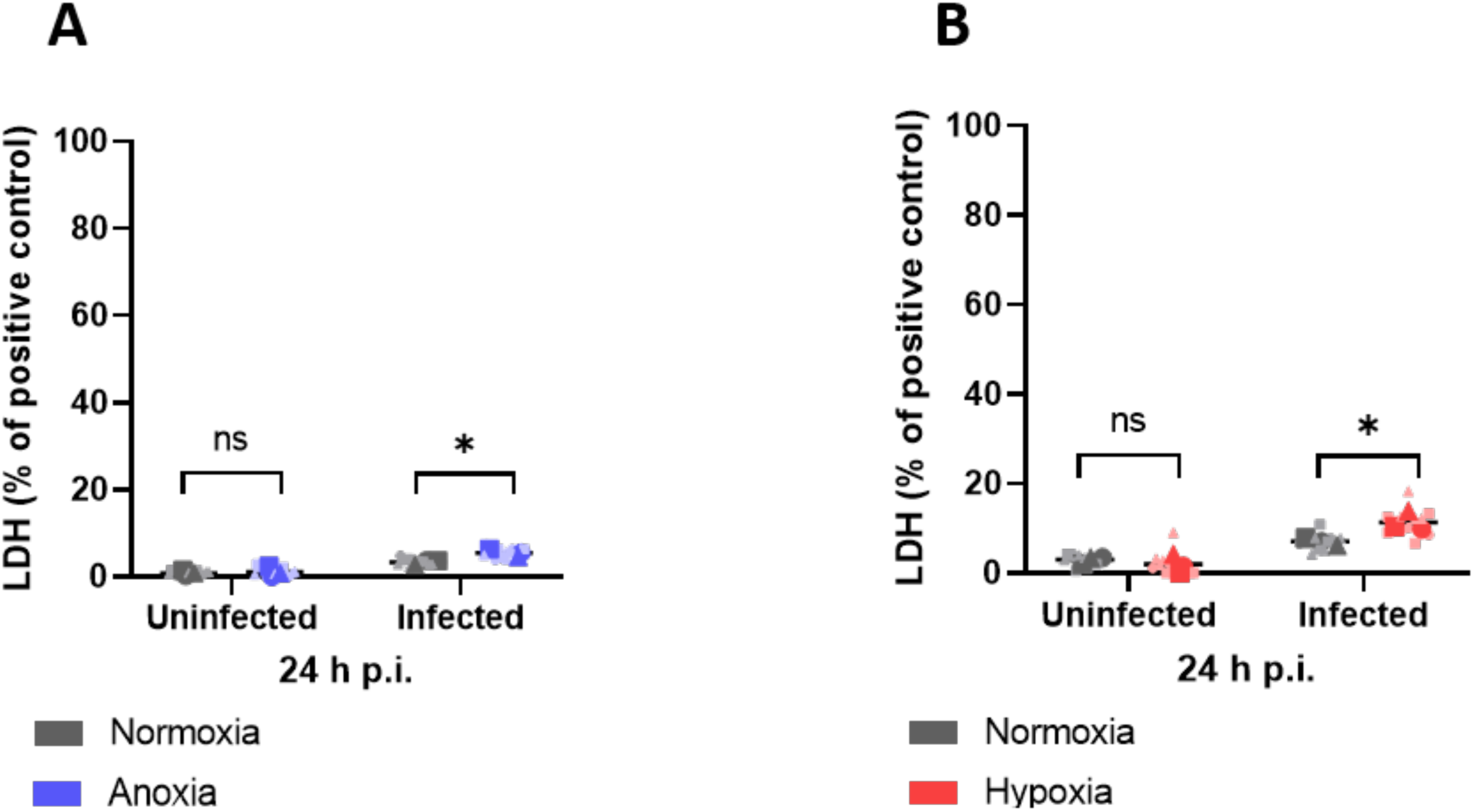
Oxygen-dependent cell death in *Salmonella-*infected HT29 cells. LDH release (cytotoxicity assay) in HT29-MTX-E12 cells, uninfected or STm-infected at 24 h p.i. under normoxia (∼21 % O₂) vs. anoxia (0 % O₂) **(A)**, and normoxia (∼21 % O₂) vs. hypoxia (1 % O₂) **(B)**. Data shown are from *n* = 3 independent experiments. Statistical analysis: Repeated Measures ANOVA with Sidak’s multiple comparisons test (95 % CI). ns = not significant, \**p* < 0.05.

**Supplementary Figure S 8:**
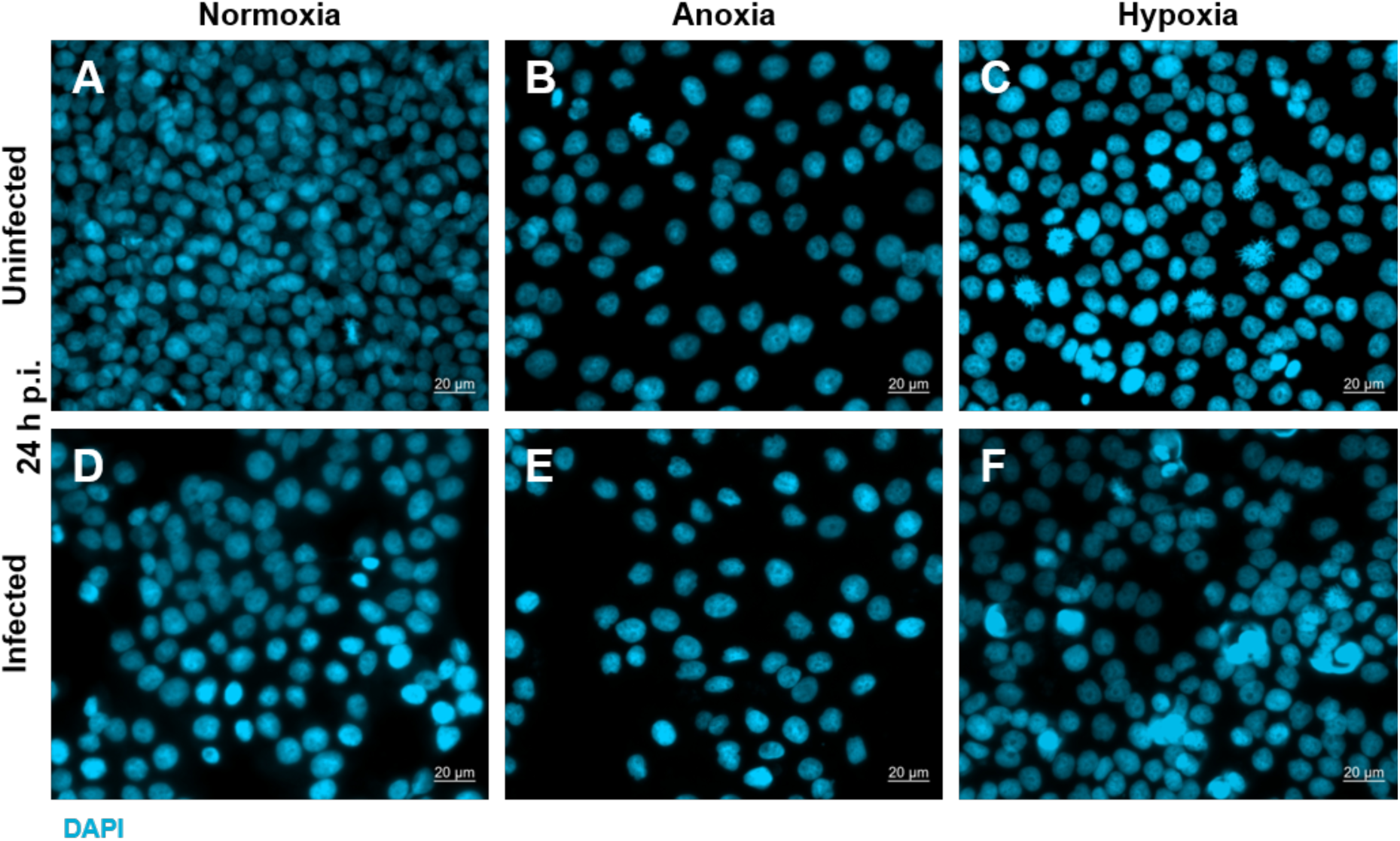
Nuclei staining of Figure 3. HT29-MTX-E12 cells were infected with microaerobically cultured STm and incubated for 24 h under anoxia (0 % O_2_), hypoxia (1 % O_2_), or normoxia (∼21 % O_2_), performing a gentamicin protection assay. Representative fluorescence microscopy images showing DAPI-stained nuclei (blue) in HIF-1α-stained HT29-MTX-E12 cells at 24 h p.i. with STm [p4889].

## References

Antonelli, A., Scarpa, E. S., & Magnani, M. (2021). Human Red Blood Cells Modulate Cytokine Expression in Monocytes/Macrophages Under Anoxic Conditions. Frontiers in Physiology, 12. 10.3389/FPHYS.2021.632682

Baik, A. H., & Jain, I. H. (2020). Turning the Oxygen Dial: Balancing the Highs and Lows. Trends in Cell Biology, 30, 516–536. 10.1016/j.tcb.2020.04.005

Behera, P., Nikhil, K. C., Kumar, A., Gali, J. M., De, A., Mohanty, A. K., Ali, M. A., & Sharma, B. (2020). Comparative proteomic analysis of Salmonella Typhimurium wild type and its isogenic fnr null mutant during anaerobiosis reveals new insight into bacterial metabolism and virulence. Microbial Pathogenesis, 140, 103936. 10.1016/J.MICPATH.2019.103936

Behrens, I., Stenberg, P., Artursson, P., & Kissel, T. (2001). Transport of lipophilic drug molecules in a new mucus-secreting cell culture model based on HT29-MTX cells. Pharmaceutical Research, 18(8), 1138–1145. 10.1023/A:1010974909998

Beuzón, C. R., Salcedo, S. P., & Holden, D. W. (2002). Growth and killing of a Salmonella enterica serovar Typhimurium sifA mutant strain in the cytosol of different host cell lines. Microbiology, 148(9), 2705–2715. 10.1099/00221287-148-9-2705/CITE/REFWORKS

Boelaert, F., Van der Stede, Y., Stoicescu, A., Amore, G., Nagy, K., Rizzi, V., Felicio, M. T. D. S., Messens, W., Pelaez, A. O., Hempen, M., Sarno, E., Thomas, D., Verdonck, F., Niskanen, T., Haussig, J., Merk, H., Dias, J. G., Barco, L., Mancin, M., … Lombard, B. (2018). The European Union summary report on trends and sources of zoonoses, zoonotic agents and food-borne outbreaks in 2017. EFSA Journal, 16(12), e05500. 10.2903/J.EFSA.2018.5500;SUBPAGE:STRING:FULL

Brumell, J. H., Tang, P., Zaharik, M. L., & Finlay, B. B. (2002). Disruption of the Salmonella-containing vacuole leads to increased replication of Salmonella enterica serovar typhimurium in the cytosol of epithelial cells. Infection and Immunity, 70(6), 3264–3270. 10.1128/IAI.70.6.3264-3270.2002;ISSUE:ISSUE:DOI

Chakraborty, S., Liu, L., Fitzsimmons, L., Porwollik, S., Kim, J. S., Desai, P., McClelland, M., & Vazquez-Torres, A. (2020). Glycolytic reprograming in Salmonella counters NOX2-mediated dissipation of ΔpH. Nature Communications 2020 11:1, 11(1), 1783-. 10.1038/s41467-020-15604-2

Constantinidou, C., Hobman, J. L., Griffiths, L., Patel, M. D., Penn, C. W., Cole, J. A., & Overton, T. W. (2006). A Reassessment of the FNR Regulon and Transcriptomic Analysis of the Effects of Nitrate, Nitrite, NarXL, and NarQP as Escherichia coli K12 Adapts from Aerobic to Anaerobic Growth. Journal of Biological Chemistry, 281(8), 4802–4815. 10.1074/JBC.M512312200

Davanzo, G. G., Ribeiro, G., dos-Santos, D., Berçot, M. R., Zaidan, I., Menezes dos Reis, L., Virgilio-da-Silva, J. V., Castelucci, B. G., Estevão, P., Souza, W. D., Bruneta, H. S., Fachi, J. L., Costa, W. L., Andrade, J. N. B., Profeta, G. S., Dias, R. R., Wassano, N. S., de Brito Monteiro, L., Aparecida da Silva Pereira, J., … Moraes-Vieira, P. M. (2026). Temporal control of macrophage pro-inflammatory phenotype by a biphasic HIF-1α regulatory program. Molecular Cell. 10.1016/J.MOLCEL.2026.07.001

den Hartog, G., Chattopadhyay, R., Ablack, A., Hall, E. H., Butcher, L. D., Bhattacharyya, A., Eckmann, L., Harris, P. R., Das, S., Ernst, P. B., & Crowe, S. E. (2016). Regulation of Rac1 and Reactive Oxygen Species Production in Response to Infection of Gastrointestinal Epithelia. PLOS Pathogens, 12(1), e1005382. 10.1371/JOURNAL.PPAT.1005382

Depping, R., Jelkmann, W., & Kosyna, F. K. (2015). Nuclear-cytoplasmatic shuttling of proteins in control of cellular oxygen sensing. Journal of Molecular Medicine, 93(6), 599–608. 10.1007/S00109-015-1276-0/FIGURES/2

Dowdell, A. S., Cartwright, I. M., Kitzenberg, D. A., Kostelecky, R. E., Mahjoob, O., Saeedi, B. J., Welch, N., Glover, L. E., & Colgan, S. P. (2022). Essential role for epithelial HIF-mediated xenophagy in control of Salmonella infection and dissemination. Cell Reports, 40(13). 10.1016/j.celrep.2022.111409

Dunn, L. L., Sharma, V., Chapin, T. K., Friedrich, L. M., Larson, C. C., Rodrigues, C., Jay-Russell, M., Schneider, K. R., & Danyluk, M. D. (2022). The prevalence and concentration of Salmonella enterica in poultry litter in the southern United States. PLOS ONE, 17(5), e0268231. 10.1371/JOURNAL.PONE.0268231

Evans, M. R., Fink, R. C., Vazquez-Torres, A., Porwollik, S., Jones-Carson, J., McClelland, M., & Hassan, H. M. (2011). Analysis of the ArcA regulon in anaerobically grown Salmonella enterica sv. Typhimurium. BMC Microbiology, 11(1), 58-. 10.1186/1471-2180-11-58/FIGURES/5

Fink, R. C., Evans, M. R., Porwollik, S., Vazquez-Torres, A., Jones-Carson, J., Troxell, B., Libby, S. J., McClelland, M., & Hassan, H. M. (2007). FNR is a global regulator of virulence and anaerobic metabolism in Salmonella enterica serovar typhimurium (ATCC 14028s). Journal of Bacteriology, 189(6), 2262–2273. 10.1128/JB.00726-06;PAGE:STRING:ARTICLE/CHAPTER

Fu, M., Sun, Y., Wu, Y., Zhou, N., Huang, M., & Li, T. (2026). Molecular strategies of Salmonella Typhimurium: from host cell invasion and metabolic hijacking to immune evasion. Frontiers in Cellular and Infection Microbiology, 16, 1753120. 10.3389/FCIMB.2026.1753120/FULL

Grzymajło, K., Dutkiewicz, A., Czajkowska, J., Carolak, E., Aleksandrowicz, A., & Waszczuk, W. (2023). Salmonella adhesion is decreased by hypoxia due to adhesion and motility structure crosstalk. Veterinary Research, 54(1), 99. 10.1186/S13567-023-01233-2

Hartmann, H., Eltzschig, H. K., Wurz, H., Hantke, K., Rakin, A., Yazdi, A. S., Matteoli, G., Bohn, E., Autenrieth, I. B., Karhausen, J., Neumann, D., Colgan, S. P., & Kempf, V. A. J. (2008). Hypoxia-Independent Activation of HIF-1 by Enterobacteriaceae and Their Siderophores. Gastroenterology, 134(3), 756–767.e6. 10.1053/J.GASTRO.2007.12.008

Henard, C. A., & Vázquez-Torres, A. (2011). Nitric Oxide and Salmonella Pathogenesis. Frontiers in Microbiology, 2(APR), 84. 10.3389/FMICB.2011.00084

Henry, T., Garcia-Del Portillo, F., & Gorvel, J. P. (2005). Identification of Salmonella functions critical for bacterial cell division within eukaryotic cells. Molecular Microbiology, 56(1), 252–267. 10.1111/J.1365-2958.2005.04540.X

Hoiseth, S. K., & Stocker, B. A. D. (1981). Aromatic-dependent Salmonella typhimurium are non-virulent and effective as live vaccines. Nature, 291(5812), 238–239. 10.1038/291238A0

Holbert, S., Barilleau, E., Yan, J., Trotereau, J., Koczerka, M., Charton, M., Le Vern, Y., Pichon, J., Grassl, G. A., Velge, P., & Wiedemann, A. (2024). The Salmonella virulence protein PagN contributes to the advent of a hyper-replicating cytosolic bacterial population. Virulence, 15(1). 10.1080/21505594.2024.2357670

Horvath, D. J., Li, B., Casper, T., Partida-Sanchez, S., Hunstad, D. A., Hultgren, S. J., & Justice, S. S. (2011). Morphological plasticity promotes resistance to phagocyte killing of uropathogenic Escherichia coli. Microbes and Infection, 13(5), 426–437. 10.1016/J.MICINF.2010.12.004

Huang, Q., You, R., Tan, M., Cai, D., Zou, H., Zhang, S., & Huang, H. (2024). HIF-1α is an important regulator of IL-8 expression in human bone marrow stromal cells under hypoxic microenvironment. Protoplasma, 261(3), 543–551. 10.1007/S00709-023-01920-Z

Hume, P. J., Singh, V., Davidson, A. C., & Koronakis, V. (2017). Swiss army pathogen: The Salmonella entry toolkit. Frontiers in Cellular and Infection Microbiology, 7(AUG). 10.3389/fcimb.2017.00348

Humphrey, S., Macvicar, T., Stevenson, A., Roberts, M., Humphrey, T. J., & Jepson, M. A. (2011). SulA-induced filamentation in Salmonella enterica serovar Typhimurium: effects on SPI-1 expression and epithelial infection. Journal of Applied Microbiology, 111(1), 185–196. 10.1111/J.1365-2672.2011.05022.X

Ikuta, K. S., Swetschinski, L. R., Aguilar, G. R., Sharara, F., Mestrovic, T., Gray, A. P., Weaver, N. D., Wool, E. E., Han, C., Hayoon, A. G., Aali, A., Abate, S. M., Abbasi-Kangevari, M., Abbasi-Kangevari, Z., Abd-Elsalam, S., Abebe, G., Abedi, A., Abhari, A. P., Abidi, H., … Naghavi, M. (2022). Global mortality associated with 33 bacterial pathogens in 2019: a systematic analysis for the Global Burden of Disease Study 2019. The Lancet, 400(10369), 2221– 2248. 10.1016/S0140-6736(22)02185-7

Imran Khan, M. (2022). Exploration of metabolic responses towards hypoxia mimetic DMOG in cancer cells by using untargeted metabolomics. Saudi Journal of Biological Sciences, 29(10), 103426. 10.1016/J.SJBS.2022.103426

Isagawa, T., Morioka, M. S., Semba, H., Sawaki, D., Sato, T., Wake, M., Sugimoto, H., Sato, S., Ono, K., Ariunbold, C. E., Pham, T. T., Tanaka, R., Kawakami, T., Ito, M., Minatsuki, S., Higashikuni, Y., Bono, H., Harada, H., Asagiri, M., … Takeda, N. (2025). LPS induces limited activation of hypoxia-inducible factor-1α in macrophages. The Journal of Biological Chemistry, 301(12), 110932. 10.1016/J.JBC.2025.110932

Jantsch, J., Wiese, M., Schödel, J., Castiglione, K., Gläsner, J., Kolbe, S., Mole, D., Schleicher, U., Eckardt, K.-U., Hensel, M., Lang, R., Bogdan, C., Schnare, M., & Willam, C. (2011). Toll-like receptor activation and hypoxia use distinct signaling pathways to stabilize hypoxia-inducible factor 1α (HIF1A) and result in differential HIF1A-dependent gene expression. Journal of Leukocyte Biology, 90(3), 551–562. 10.1189/JLB.1210683

Jennewein, J., Matuszak, J., Walter, S., Felmy, B., Gendera, K., Schatz, V., Nowottny, M., Liebsch, G., Hensel, M., Hardt, W. D., Gerlach, R. G., & Jantsch, J. (2015). Low-oxygen tensions found in Salmonella-infected gut tissue boost Salmonella replication in macrophages by impairing antimicrobial activity and augmenting Salmonella virulence. Cellular Microbiology, 17(12), 1833–1847. 10.1111/cmi.12476

Jiang, L., Li, X., Lv, R., & Feng, L. (2019). LoiA directly represses lon gene expression to activate the expression of Salmonella pathogenicity island-1 genes. Research in Microbiology, 170(3), 131–137. 10.1016/j.resmic.2019.01.001

Justice, S. S., Hunstad, D. A., Cegelski, L., & Hultgren, S. J. (2008). Morphological plasticity as a bacterial survival strategy. Nature Reviews Microbiology 2008 6:2, 6(2), 162–168. 10.1038/nrmicro1820

Kansakar, P., Gupta, S., Mallick, A. I., Wren, B. W., Aksoy, E., Elmi, A., & Gundogdu, O. (2025). Host-Derived Reactive Oxygen Species in the Gut Epithelium: Defence Mechanism and Target of Bacterial Subversion. Antioxidants 2025, Vol. 14, Page 1156, 14(10), 1156. 10.3390/ANTIOX14101156

Knodler, L. A., Nair, V., & Steele-Mortimer, O. (2014). Quantitative Assessment of Cytosolic Salmonella in Epithelial Cells. PLOS ONE, 9(1), e84681. 10.1371/JOURNAL.PONE.0084681

Lee, C. A., Jones, B. D., & Falkow, S. (1992). Identification of a Salmonella typhimurium invasion locus by selection for hyperinvasive mutants. Proceedings of the National Academy of Sciences of the United States of America, 89(5), 1847–1851. 10.1073/PNAS.89.5.1847;WGROUP:STRING:PUBLICATION

Lee, P., Chandel, N. S., & Simon, M. C. (2020). Cellular adaptation to hypoxia through hypoxia inducible factors and beyond. Nature Reviews. Molecular Cell Biology, 21(5), 268–283. 10.1038/S41580-020-0227-Y

Lensmire, J. M., Pratt, Z. L., Wong, A. C. L., & Kaspar, C. W. (2018). Phosphate and carbohydrate facilitate the formation of filamentous Salmonella enterica during osmotic stress. Microbiology (United Kingdom), 164(12), 1503–1513. 10.1099/MIC.0.000731/CITE/REFWORKS

Litvak, Y., Byndloss, M. X., & Bäumler, A. J. (2018). Colonocyte metabolism shapes the gut microbiota. Science, 362(6418). 10.1126/SCIENCE.AAT9076;PAGE:STRING:ARTICLE/CHAPTER

Loboda, A., Jozkowicz, A., & Dulak, J. (2012). HIF-1 versus HIF-2 — Is one more important than the other? Vascular Pharmacology, 56(5–6), 245–251. 10.1016/J.VPH.2012.02.006

Lyu, Z., Wilson, C., Weiss, K., Lewis, S., Fredrick, K., Margolin, W., & Ling, J. (2025). Ribosome deficiency induces Salmonella filamentation within host cells. mBio, 16(8), 1–18. 10.1128/MBIO.01417-25

Martínez-Moya, M., De Pedro, M. A., Schwarz, H., & García-Del Portillo, F. (1998). Inhibition of Salmonella intracellular proliferation by non-phagocytic eucaryotic cells. Research in Microbiology, 149(5), 309–318. 10.1016/S0923-2508(98)80436-1

Mattick, K. L., Phillips, L. E., Jørgensen, F., Lappin-Scott, H. M., & Humphrey, T. J. (2003). Filament formation by Salmonella spp. Inoculated into liquid food matrices at refrigeration temperatures, and growth patterns when warmed. Journal of Food Protection, 66(2), 215–219. 10.4315/0362-028X-66.2.215

McGettrick, A. F., & O’Neill, L. A. J. (2020). The Role of HIF in Immunity and Inflammation. Cell Metabolism, 32(4), 524–536. 10.1016/J.CMET.2020.08.002

McLure, A., Shadbolt, C., Desmarchelier, P. M., Kirk, M. D., & Glass, K. (2022). Source attribution of salmonellosis by time and geography in New South Wales, Australia. BMC Infectious Diseases 2021 22:1, 22(1), 14-. 10.1186/S12879-021-06950-7

Mergani, A. E., Meurer, M., Wiebe, E., Dümmer, K., Wirz, K., Lehmann, J., Brogden, G., Schenke, M., Künnemann, K., Naim, H. Y., Grassl, G. A., von Köckritz-Blickwede, M., & Seeger, B. (2023). Alteration of cholesterol content and oxygen level in intestinal organoids after infection with Staphylococcus aureus. FASEB Journal : Official Publication of the Federation of American Societies for Experimental Biology, 37(12). 10.1096/FJ.202300799R

Mueller-Doblies, D., Speed, K. C. R., Kidd, S., & Davies, R. H. (2018). Salmonella Typhimurium in livestock in Great Britain - trends observed over a 32-year period. Epidemiology and Infection, 146(4), 409–422. 10.1017/S095026881800002X

Nikhil, K. C., Noatia, L., Priyadarsini, S., Pashupathi, M., Gali, J. M., Ali, M. A., Behera, S. K., Sharma, B., Roychoudhury, P., Kumar, A., & Behera, P. (2022). Recoding anaerobic regulator fnr of Salmonella Typhimurium attenuates it’s pathogenicity. Microbial Pathogenesis, 168, 105591. 10.1016/J.MICPATH.2022.105591

O’Mara, M., Zhang, S., Fergus, C., Kelly, V. P., & Knaus, U. G. (2026). Epithelial barrier DUOX2 serves as early immune defense in intestinal pathogen control. Mucosal Immunology, 19(3). 10.1016/j.mucimm.2026.04.004

Peter, S. K., Mutiso, J. M., Ngetich, M., Mbae, C., & Kariuki, S. (2023). Seroprevalence of non-typhoidal Salmonella disease and associated factors in children in Mukuru settlement in Nairobi County, Kenya. PloS One, 18(7). 10.1371/JOURNAL.PONE.0288015

Peyssonnaux, C., Datta, V., Cramer, T., Doedens, A., Theodorakis, E. A., Gallo, R. L., Hurtado-Ziola, N., Nizet, V., & Johnson, R. S. (2005). HIF-1α expression regulates the bactericidal capacity of phagocytes. The Journal of Clinical Investigation, 115(7), 1806–1815. 10.1172/JCI23865

Pral, L. P., Fachi, J. L., Corrêa, R. O., Colonna, M., & Vinolo, M. A. R. (2021). Hypoxia and HIF-1 as key regulators of gut microbiota and host interactions. Trends in Immunology, 42(7), 604–621. 10.1016/J.IT.2021.05.004

Priyadarsini, S., Mani, P., Singh, R., Nikhil, K. C., Sahoo, P. R., Kesavan, M., Saxena, M., Sahoo, M., Saini, M., & Kumar, A. (2024). Deletion of both anaerobic regulator genes fnr and narL compromises the colonization of Salmonella Typhimurium in mice model. World Journal of Microbiology & Biotechnology, 40(12). 10.1007/S11274-024-04179-5

Ranjan, A., Chandna, M., Stevens, N. J., Kandil, J., Dinh, B., Kuhn, M., Mian, N., Tran, B., Hamid, A., Kim, P., & Desin, T. S. (2026). Salmonella Infections: Global Trends and Emerging Challenges. Microorganisms, 14(4). 10.3390/MICROORGANISMS14040816

Rhen, M. (2019). Salmonella and Reactive Oxygen Species: A Love-Hate Relationship. Journal of Innate Immunity, 11(3), 216. 10.1159/000496370

Rius, J., Guma, M., Schachtrup, C., Akassoglou, K., Zinkernagel, A. S., Nizet, V., Johnson, R. S., Haddad, G. G., & Karin, M. (2008). NF-κB links innate immunity to the hypoxic response through transcriptional regulation of HIF-1α. Nature 2008 453:7196, 453(7196), 807–811. 10.1038/nature06905

Rivera-Chávez, F., & Bäumler, A. J. (2015). The Pyromaniac Inside You: Salmonella Metabolism in the Host Gut. Annual Review of Microbiology, 69(1), 31–48. 10.1146/ANNUREV-MICRO-091014-104108/CITE/REFWORKS

Robrahn, L., Dupont, A., Jumpertz, S., Zhang, K., Holland, C. H., Guillaume, J., Rappold, S., Roth, J., Cerovic, V., Saez-Rodriguez, J., Hornef, M. W., & Cramer, T. (2022). Stabilization but No Functional Influence of HIF-1α Expression in the Intestinal Epithelium during Salmonella Typhimurium Infection. Infection and Immunity, 90(2). 10.1128/IAI.00222-21

Röder, J., & Hensel, M. (2020). Presence of SopE and mode of infection result in increased Salmonella-containing vacuole damage and cytosolic release during host cell infection by Salmonella enterica. Cellular Microbiology, 22(5). 10.1111/CMI.13155

Roger, Y., Sardiné-Rama, A., Bosacoma, A., Gómez, I., Fernández-Hernández, R., Jimenez-Trinidad, F. R., Rodríguez, C., Bonjoch, C., Almendros, I., Marhuenda, E., Urrutia, A. A., Peracaula, M., Castellà, M., Blanco, I., Ramírez, A., Peinado, V. I., Barberà, J. A., & Tura-Ceide, O. (2026). Understanding the Impact of Hypoxia on Pulmonary Artery Endothelial Cells in Chronic Thromboembolic Pulmonary Hypertension Patients. International Journal of Molecular Sciences, 27(7). 10.3390/IJMS27073207

Rosenberger, C. M., & Finlay, B. B. (2002). Macrophages Inhibit Salmonella Typhimurium Replication through MEK/ERK Kinase and Phagocyte NADPH Oxidase Activities. Journal of Biological Chemistry, 277(21), 18753–18762. 10.1074/JBC.M110649200

Rosenberger, C. M., Gallo, R. L., & Finlay, B. B. (2004). Interplay between antibacterial effectors: A macrophage antimicrobial peptide impairs intracellular Salmonella replication. Proceedings of the National Academy of Sciences of the United States of America, 101(8), 2422–2427. 10.1073/PNAS.0304455101;WGROUP:STRING:PUBLICATION

Sanni, A. O., Onyango, J., Rota, A. F., Mikecz, O., Usman, A., PicaCiamarra, U., & Fasina, F. O. (2023). Underestimated economic and social burdens of non-Typhoidal Salmonella infections: The One Health perspective from Nigeria. One Health, 16. 10.1016/j.onehlt.2023.100546

Shelton, C. D., Yoo, W., Shealy, N. G., Torres, T. P., Zieba, J. K., Calcutt, M. W., Foegeding, N. J., Kim, D., Kim, J., Ryu, S., & Byndloss, M. X. (2022). Salmonella enterica serovar Typhimurium uses anaerobic respiration to overcome propionate-mediated colonization resistance. Cell Reports, 38(1), 110180. 10.1016/J.CELREP.2021.110180

Song, Y., Ni, T., Zhao, Y., Sang, Z., Wang, Q., Xia, X., Liu, C., Zhang, W., Li, S., Deng, B., Wu, P., Tan, J., Li, Z., & Li, W. (2025). Reactive oxygen species and reactive nitrogen species are double-edged swords in Salmonella infection. Archives of Microbiology 2025 207:9, 207(9), 215-. 10.1007/S00203-025-04420-1

Tack, B., Vita, D., Mbuyamba, J., Nketo, J., Ntangu, E., Phoba, M.-F., Luyindula, A., Nkoji, G., Vuvu, H., Heroes, A.-S., Im, J., Tadesse, B. T., Siribie, M., Jeon, H., Marks, F., Hardy, L., Allegaert, K., Vlieghe, E., Toelen, J., … Lunguya, O. (2026). Efficacy of susceptibility-matched antibiotic treatment of nontyphoidal Salmonella bloodstream infections: a prospective observational study in hospitalized children under 5 in the Democratic of Congo. Clinical Microbiology and Infection, 32(4), 593–602. 10.1016/J.CMI.2025.12.015

Taylor, C. T., & Colgan, S. P. (2017). Regulation of immunity and inflammation by hypoxia in immunological niches. Nature Reviews Immunology 2017 17:12, 17(12), 774–785. 10.1038/nri.2017.103

Van Uden, P., Kenneth, N. S., & Rocha, S. (2008). Regulation of hypoxia-inducible factor-1alpha by NF-kappaB. The Biochemical Journal, 412(3), 477–484. 10.1042/BJ20080476

Vazquez-Torres, A., Jones-Carson, J., Mastroeni, P., Ischiropoulos, H., & Fang, F. C. (2000). Antimicrobial actions of the NADPH phagocyte oxidase and inducible nitric oxide synthase in experimental salmonellosis. I. Effects on microbial killing by activated peritoneal macrophages in vitro. The Journal of Experimental Medicine, 192(2), 227–236. 10.1084/JEM.192.2.227

Walter, S., Schatz, V., Petzold, J., Schmidt, C., Hoffmann, S., Jantsch, J., & Gerlach, R. G. (2025). O2-dependent incapacitation of the Salmonella pathogenicity island 1 repressor HilE. Frontiers in Cellular and Infection Microbiology, 15. 10.3389/FCIMB.2025.1434254/PDF

Wang, Z., Sun, J., Xia, T., Liu, Y., Fu, J., Lo, Y. K., Chang, C., Yan, A., & Liu, X. (2018). Proteomic Delineation of the ArcA Regulon in Salmonella Typhimurium During Anaerobiosis. Molecular & Cellular Proteomics : MCP, 17(10), 1937. 10.1074/MCP.RA117.000563

WHO. (2018, February 19). Salmonella (non-typhoidal). https://www.who.int/en/news-room/fact-sheets/detail/salmonella-(non-typhoidal)

Xia, M., Huang, R., Sun, Y., Semenza, G. L., Aldred, S. F., Witt, K. L., Inglese, J., Tice, R. R., & Austin, C. P. (2009). Identification of chemical compounds that induce HIF-1alpha activity. Toxicological Sciences : An Official Journal of the Society of Toxicology, 112(1), 153–163. 10.1093/TOXSCI/KFP123

Yoo, W., Shealy, N. G., Zieba, J. K., Torres, T. P., Baltagulov, M., Thomas, J. D., Shelton, C. D., McGovern, A. G., Foegeding, N. J., Olsan, E. E., & Byndloss, M. X. (2024). Salmonella Typhimurium expansion in the inflamed murine gut is dependent on aspartate derived from ROS-mediated microbiota lysis. Cell Host & Microbe, 32(6), 887–899.e6. 10.1016/J.CHOM.2024.05.001

Zheng, L., Kelly, C. J., & Colgan, S. P. (2015). Physiologic hypoxia and oxygen homeostasis in the healthy intestine. A Review in the Theme: Cellular Responses to Hypoxia. Am. J. Physiol. Cell Physiol., 309(6), C350–C360. 10.1152/AJPCELL.00191.2015

